# The Road to Chronicity: Systematic Optimization of a Murine Chronic *Pseudomonas aeruginosa* Lung Infection Model Using Clinically Adapted Cystic Fibrosis Isolates

**DOI:** 10.64898/2026.12.10.772787

**Authors:** Taylor B. Franklin, Tyler Gray, Suzanne L. Meinig, Meredith J. Zeller, Isaac L. Hughes, Allison S. Volmer, Stephen J. Klawa, Micah J. Papanikolas, Shreeya Bhonge, Quincy K. Snyder, Agathe S. Ceppe, Rachel L. Graham, Ralph S. Baric, Ronit Freeman, Jonathan C. Schisler, Alessandra Livraghi-Butrico, Matthew C. Wolfgang

**Affiliations:** Marsico Lung Institute, University of North Carolina at Chapel Hill, Chapel Hill, NC, USA; Department of Microbiology and Immunology, University of North Carolina at Chapel Hill, Chapel Hill, NC, USA; Department of Applied Physical Sciences, University of North Carolina at Chapel Hill, Chapel Hill, NC, USA; Department of Epidemiology, Gillings School of Global Public Health, University of North Carolina at Chapel Hill, Chapel Hill, NC, USA; Department of Pharmacology, University of North Carolina at Chapel Hill, Chapel Hill, NC, USA; McAllister Heart Institute, University of North Carolina at Chapel Hill, Chapel Hill, NC, USA; Division of Pulmonary Diseases and Critical Care Medicine, Department of Medicine, University of North Carolina at Chapel Hill, Chapel Hill, NC, USA

**Keywords:** Pseudomonas aeruginosa, chronic lung infection, cystic fibrosis, murine model, agar beads, βENaC, clinical isolates, latent class analysis, translational fidelity, muco-obstructive disease

## Abstract

Chronic lung infection with *Pseudomonas aeruginosa* (Pa) is a major cause of morbidity in cystic fibrosis (CF) and other muco-obstructive airway diseases. The bacterial phenotypes associated with persistent infection and the interplay between bacterial strain, embedding matrix, and host airway phenotype remain incompletely defined. We characterized clinical Pa isolates by phenotypic profiling and identified three phenotypic classes using latent class analysis. Seven-day infection studies revealed that these classes differed in their ability to establish lung infection without acute lethality. Selected isolates were evaluated over 28 days in wild-type (WT) C57BL/6J, gut-corrected F508del CF, and βENaC-transgenic (βENaC-Tg) mice using agar and alginate beads. We compared 16 model combinations across 25 outcome measures, integrating bacterial persistence, airway inflammation, histopathology, and tissue remodeling, and assessed similarity to human CF airway inflammatory profiles and separation from sterile-bead controls. βENaC-Tg mice infected with a chronically adapted clinical isolate embedded in agar beads were the only group in which all mice sampled at day 28 retained detectable lung bacteria. This model also ranked highly for chronicity, neutrophilic inflammation, and separation in bacterial burden from controls. WT mice infected with the same isolate in agar beads provided a more readily accessible, lower-cost alternative. Agar generally favored bacterial persistence, whereas group-level bacterial burden was more closely associated with inflammation and pathology in alginate-based models. We identified a reduced set of informative endpoints and sampling time points, estimated sample sizes for future therapeutic studies, and evaluated practical considerations for model selection. Together, these findings link bacterial phenotypic variation to infection outcomes and provide a framework for selecting models of chronic Pa lung infection suited to specific mechanistic and therapeutic questions.

## Introduction

Chronic lung infection with *Pseudomonas aeruginosa* (Pa) is a hallmark of cystic fibrosis (CF) and a major contributor to progressive lung disease, morbidity, and mortality [1,2]. Defective CFTR-mediated chloride and bicarbonate transport dehydrates the airway surface and impairs mucociliary clearance, favoring persistent bacterial colonization and biofilm formation [3,4]. During chronic infection, Pa adapts to the airway environment in ways that promote persistence, immune evasion, and antibiotic resistance [5,6]. Once established, these infections are rarely eradicated, even with intensive antimicrobial therapy. Chronic Pa infection is also a clinical problem in non-CF bronchiectasis, where Pa is detected in 12–30% of patients and is associated with accelerated lung function decline and increased mortality [7,8]. It complicates chronic obstructive pulmonary disease (COPD), particularly in patients with advanced disease and frequent exacerbations [9,10], and primary ciliary dyskinesia (PCD) [11,12]. Impaired mucociliary clearance, mucus accumulation, and neutrophilic inflammation are common to these diseases, making models developed in the context of CF potentially useful for studying chronic infection in other muco-obstructive airway diseases.

Animal models of Pa lung infection have been used for decades, yet mortality, rapid bacterial clearance, and variability in the host response remain common problems [13,14,15]. The most widely used approach to establishing persistent infection involves intratracheal delivery of bacteria embedded in agar beads [16,17]. The beads lodge in the airways, where bacteria form biofilm-like communities that can persist for up to 35 days in immunocompetent mice [16]. Limitations include the need for surgical delivery, mortality rates as high as 45% in some mouse strains [18], and variability in the distribution of bacteria and inflammation within the lung. The bacterial strain, embedding matrix, and host genetic background/lung phenotype can each influence infection outcomes, but relatively little is known about how these variables interact.

We used three mouse backgrounds with distinct airway phenotypes. Wild-type (WT) C57BL/6J mice have normal mucociliary clearance. Congenic C57BL/6J gut-corrected F508del CF mice have impaired CFTR function but do not develop spontaneous pulmonary mucus obstruction [19]. Scnn1b-Tg (βENaC-Tg) mice overexpress the epithelial sodium channel β-subunit in the airway epithelium, producing mucus hyperconcentration, impaired clearance, spontaneous inflammation, and airway remodeling [20,21,22]. A recent study established chronic Pa infection in Scnn1b-Tg mice using agar beads prepared with synthetic CF sputum medium [23]. However, direct comparisons of multiple clinical isolates, embedding matrices, and host backgrounds remain limited.

Bacteria can be delivered directly to the lung as a planktonic suspension or embedded in a gel-like matrix. Planktonic inocula typically produce either rapid clearance or acute, potentially lethal infection [18,24]. A popular embedding matrix to model chronic Pa infection in several animal models is agar [13,16,25,26,27,28]. Embedding Pa in agar beads delays immune clearance and allows bacterial growth in microcolonies resembling those in CF sputum [16,29]. Bead size and uniformity are important: large beads or aggregates may obstruct airways, whereas small beads may be cleared too rapidly [30] or disseminate in the alveolar space causing pneumonia. Even within the reported size range of 15–205 µm, bead diameter affects lung deposition and the inflammatory response [30]. Alginate, a polysaccharide produced by mucoid Pa, has also been used as an embedding matrix [30,31,32,33]. Alginate beads do not require removal of mineral oil and their preparation is more amenable to standardization and quality control. Their negative charge may also be relevant when evaluating positively charged antibiotics [34,35]. However, alginate appears to be less stable *in vivo* than agar and may release bacteria more readily [35]. Despite the use of both matrices in chronic infection studies, their effects on bacterial persistence and the associated host response have not been directly compared in detail.

Finally, bacterial strain selection is another important determinant of infection outcome. Laboratory strains such as PAO1 and PA14 are genetically tractable but often produce acute lethal infection or are rapidly cleared [24,36]. Lung-adapted clinical isolates from people with CF are more likely to establish persistent infections, although their behavior in animal models varies considerably [18,37]. During chronic CF infection, Pa adapts to a heterogeneous airway environment characterized by hypoxia, oxidative stress, immune pressure, and nutrient limitation [5,38,39]. Adaptation is often associated with increased mucoidy and biofilm formation, slower growth, reduced motility, altered quorum sensing and protease production, hypermutability, and antibiotic resistance [5,37,40,41,42]. Studies of longitudinal clinical isolates have identified convergent mutations in global regulators (lasR, mucA, mexT), motility genes (pilA, fliC), iron acquisition genes (pvdS, phuR), and stress response genes (rpoN, mutS) [6,38,43,44]. However, individual phenotypes are poor predictors of infection outcome. Isolates with high biofilm formation can differ in their ability to persist, as can sequential isolates from the same patient [18,37]. These observations suggest that persistence depends on combinations of adaptive traits and their interaction with the host environment.

We sought to identify bacterial phenotypic profiles associated with the establishment of persistent lung infection and to determine how bacterial strain, embedding matrix, and host background influence chronic infection and disease. We characterized clinical isolates from people with CF, identified phenotypic classes, and compared infection outcomes among representative isolates. We then evaluated selected isolates in three mouse backgrounds using two matrices, assessing bacterial burden, airway inflammation, histopathology, and tissue remodeling over 28 days. By comparing persistence, resemblance to human CF airway disease, and the separation of infection-associated responses from baseline variation, we defined the relative advantages and limitations of the models for mechanistic and therapeutic studies.

## Results

### Clinical Pa isolates exhibit distinct phenotypic profiles associated with chronic infection

We characterized a panel of clinical Pa isolates recovered from respiratory specimens collected from people with CF (**Table 1**) using a series of phenotypic assays (**Table 2**). The isolates represented different stages of lung infection and varied in growth rate, mucoidy, biofilm formation, motility, protease production, antibiotic resistance, and colony morphology.

**Table 1.** Summary. Characteristics of people with CF from whom Pa isolates were obtained (see extended Table 1).

| **PA strain** | **Year of isolation** | **df508 copies** | **Age (yr)** | **Sex** | **Lung Function (%FEV)** | **Abx Usage** | **CST** | **Vanc** | **Lin** | **BAC** | **Dox** | **AZ** | **TOB** | **CIP** | **Beta** | **Total Classes** |
|---|---|---|---|---|---|---|---|---|---|---|---|---|---|---|---|---|
| Paer1 | 2018 | 1 | 20 | F | 68 | Augmentin, aztreonam lysine, ciprofloxacin, tobramycin |  |  |  |  |  |  | 1 | 1 | 1 | 3 |
| Paer2 | 2018 | 2 | 24 | F | 48 | Azithromycin, cefepime, doxycycline hyclate, bactrim, tobramycin |  |  |  | 1 | 1 | 1 | 1 |  | 1 | 5 |
| Paer3 | 2018 | 1 | 22 | M | 44 | Aztreonam lysine, ciprofloxacin, linezolid, vancomycin |  | 1 | 1 |  |  |  |  | 1 | 1 | 4 |
| Paer4 | 2018 | 0 | 43 | F | 73 | Doxycycline hyclate |  |  |  |  | 1 |  |  |  |  | 1 |
| Paer5 | 2018 | 2 | 37 | F | 34 | Azithromycin, aztreonam lysine, tobramycin |  |  |  |  |  | 1 | 1 |  | 1 | 3 |
| Paer6 | 2018 | 1 | 21 | M | 51 | None |  |  |  |  |  |  |  |  |  | 0 |
| Paer7 | 2018 | 2 | 31 | M | 76 | Tobramycin |  |  |  |  |  |  | 1 |  |  | 1 |
| Paer9 | 2018 | 0 | 43 | F | 76 | Doxycycline |  |  |  |  | 1 |  |  |  |  | 1 |
| Paer10 | 2018 | 1 | 25 | M | 48 | Aztreonam, colistin, tobramycin | 1 |  |  |  |  |  | 1 |  | 1 | 3 |
| Paer11 | 2018 | 2 | 20 | M | 73 | Azithromycin, aztreonam |  |  |  |  |  | 1 |  |  | 1 | 2 |
| Paer12 | 2018 | 2 | 38 | F | 33 | Azithromycin, aztreonam, tobramycin |  |  |  |  |  | 1 | 1 |  | 1 | 3 |
| Paer13 | 2018 | 1 | 23 | F | 67 | Tobramycin |  |  |  |  |  |  | 1 |  |  | 1 |
| Paer14 | 2018 | 2 | 37 | F | 34 | Azithromyci, aztreonam, ciprofloxacin, tobramycin |  |  |  |  |  | 1 | 1 | 1 | 1 | 4 |
| Paer15 | 2012 | 2 | 34 | F | 49 | Tobramycin |  |  |  |  |  |  | 1 |  |  | 1 |
| Paer16 | 2010 | 1 | 22 | F | 78 | Tobramycin |  |  |  |  |  |  | 1 |  |  | 1 |
| Paer17 | 2012 | 1 | 12 | F | 49 | Tobramycin |  |  |  |  |  |  | 1 |  |  | 1 |
| Paer18 | 2012 | 2 | 19 | F | 60 | Tobramycin |  |  |  |  |  |  | 1 |  |  | 1 |
| Paer19 | 2011 | 2 | 12 | F | 55 | None |  |  |  |  |  |  |  |  |  | 0 |
| Paer20 | 2011 | 1 | 23 | F | 46 | Tobramycin |  |  |  |  |  |  | 1 |  |  | 1 |
| Paer21 | 2011 | 2 | 29 | F | 36 | Tobramycin |  |  |  |  |  |  | 1 |  |  | 1 |
| Paer22 | 2011 | 1 | 18 | M | 90 | None |  |  |  |  |  |  |  |  |  | 0 |
| Paer23 | 2011 | 2 | 10 | F | 35 | Tobramycin |  |  |  |  |  |  | 1 |  |  | 1 |
| Paer24 | 2011 | 2 | 19 | M | 78 | None |  |  |  |  |  |  |  |  |  | 0 |
| Paer25 | 2011 | 2 | 31 | F | 55 | Tobramycin |  |  |  |  |  |  | 1 |  |  | 1 |
| Paer26 | 2011 | 2 | 12 | M | 68 | Tobramycin |  |  |  |  |  |  | 1 |  |  | 1 |
| Paer27 | 2012 | 0 | 18 | F | 71 | Aztreonam |  |  |  |  |  |  |  |  | 1 | 1 |
| Paer28 | 2011 | 1 | 25 | M | 69 | None |  |  |  |  |  |  |  |  |  | 0 |
| Paer29 | 2010 | 2 | 50 | F | 41 | Aztreonam |  |  |  |  |  |  |  |  | 1 | 1 |
| Paer30 | 2010 | 2 | 25 | M | 42 | Tobramycin |  |  |  |  |  |  | 1 |  |  | 1 |
| Paer31 | 2010 | 0 | 3 | F |  | Oxacillin |  |  |  |  |  |  |  |  | 1 | 1 |
| Paer32 | 2010 | 2 | 19 | F | 41 | Tobramycin |  |  |  |  |  |  | 1 |  |  | 1 |
| Paer33 | 2010 | 1 | 22 | F | 78 | Tobramycin |  |  |  |  |  |  | 1 |  |  | 1 |
| Paer34 | 2010 | 2 | 3 | M |  | None |  |  |  |  |  |  |  |  |  | 0 |
| Paer35 | 2011 | 2 | 3 | F |  | None |  |  |  |  |  |  |  |  |  | 0 |
| Paer36 | 2011 | 2 | 12 | F | 55 | None |  |  |  |  |  |  |  |  |  | 0 |
| Paer37 | 2011 | 2 | 20 | F | 72 | Tobramycin |  |  |  |  |  |  | 1 |  |  | 1 |
| Paer38 | 2011 | 2 | 12 | M | 68 | Tobramycin |  |  |  |  |  |  | 1 |  |  | 1 |
| Paer40 | 2011 | 2 | 18 | M | 78 | None |  |  |  |  |  |  |  |  |  | 0 |
| Paer41 | 2011 | 1 | 1 | M |  | Tobramycin |  |  |  |  |  |  | 1 |  |  | 1 |
| Paer42 | 2011 | 1 | 18 | M | 90 | None |  |  |  |  |  |  |  |  |  | 0 |
| Paer43 | 2011 | 2 | 9 | F | 35 | Tobramycin |  |  |  |  |  |  | 1 |  |  | 1 |
| Paer44 | 2011 | 2 | 25 | M | 27 | Aztreonam, colistin | 1 |  |  |  |  |  |  |  | 1 | 2 |
| Paer45 | 2011 | 2 | 28 | F | 36 | Tobramycin |  |  |  |  |  |  | 1 |  |  | 1 |
| Paer46 | 2011 | 1 | 2 | M |  | Tobramycin |  |  |  |  |  |  | 1 |  |  | 1 |
| Paer47 | 2011 | 2 | 26 | F | 67 | Azithromycin |  |  |  |  |  | 1 |  |  |  | 1 |
| Paer48 | 2012 | 2 | 8 | M | 73 | None |  |  |  |  |  |  |  |  |  | 0 |
| Paer49 | 2010 | 1 | 2 | M |  | None |  |  |  |  |  |  |  |  |  | 0 |
| Paer50 | 2010 | 2 | 1 | M |  | None |  |  |  |  |  |  |  |  |  | 0 |

**Table 2.** Characteristics of clinical *P. aeruginosa* strains used in this study. *All strains are CF clinical isolates except PAO1 (laboratory reference strain). Age = patient age at isolation (years). FEV1 = percent predicted forced expiratory volume in one second at isolation. Mucoidy assessed at 72 h. Swim and Twitch = motility zone diameter (cm). Protease = skim milk agar clearance score (0-3). Biofilm = crystal violet assay OD550. DT = doubling time (min). Antibiotic susceptibility reported as MIC clinical breakpoint scores: S = 0 (susceptible), I = 1 (intermediate), R = 2-3 (resistant). ATM = aztreonam, CAZ = ceftazidime, CIP = ciprofloxacin, CST = colistin, MEM = meropenem, PIP = piperacillin, TOB = tobramycin. Cluster = latent class analysis group assignment from DPI7 in vivo screen (19 strains tested; blank = not tested in vivo). Genome accession numbers from NCBI GenBank (15 strains sequenced for in vivo studies). All strains except Paer16 have been deposited with BEI Resources*.

| **Strain** | **Age** | **FEV1 (%)** | **Mucoid** | **DT (min)** | **Biofilm (OD550)** | **Swim (cm)** | **Twitch (cm)** | **Prot.** | **ATM** | **CAZ** | **CIP** | **CST** | **MEM** | **PIP** | **TOB** | **Cluster** | **NCBI Accession** | **Notes** |
|---|---|---|---|---|---|---|---|---|---|---|---|---|---|---|---|---|---|---|
| **PAO1** | - | - | N | 42 | 0.17 | 3.1 | 2.7 | 3 | 0 | 0 | 0 | 1 | 0 | 0 | 0 | 3 |  |  |
| Paer1 | 20 | 68 | Y | 47 | 0.18 | 1.7 | 1.9 | 3 | 0 | 0 | 0 | 1 | 0 | 0 | 2 |  |  |  |
| Paer2 | 24 | 48 | N | 66 | 0.17 | 3.3 | 1.5 | 3 | 0 | 0 | 0 | 1 | 0 | 0 | 1 |  |  |  |
| **Paer3** | 22 | 44 | Y | 48 | 0.49 | 0 | 0.9 | 3 | 1 | 1 | 0 | 0 | 0 | 0 | 3 | 1 |  |  |
| Paer4 | 43 | 73 | N | 39 | 0.16 | 4.2 | 1.4 | 1 | 0 | 0 | 1 | 0 | 0 | 0 | 0 |  |  |  |
| **Paer5** | 37 | 34 | N | 75 | 0.02 | 0 | 1 | 2 | 3 | 1 | 3 | 0 | 3 | 0 | 2 | 2 | CP080288 |  |
| Paer6 | 21 | 51 | Y | 45 | 0.2 | 4.2 | 1.7 | 1 | 0 | 0 | 0 | 0 | 0 | 0 | 2 |  |  |  |
| Paer7 | 31 | 76 | Y | 56 | 0.39 | 1.2 | 1.4 | 2 | 0 | 0 | 0 | 0 | 0 | 0 | 0 |  |  |  |
| Paer8 | 32 | 52 | N |  |  | 0 | 0.8 | 0 | 3 | 0 | 1 | 3 | 0 | 0 | 2 |  |  |  |
| Paer9 | 43 | 76 | N | 50 | 0.1 | 3.3 | 1.8 | 1 | 0 | 0 | 3 | 0 | 0 | 0 | 0 |  |  |  |
| Paer10 | 25 | 48 | N | 51 | 0.09 | 0.5 | 1.9 | 3 | 0 | 0 | 0 | 1 | 0 | 0 | 3 |  |  |  |
| **Paer11** | 20 | 73 | Y | 89 | 0.18 | 0.5 | 1.4 | 2 | 0 | 0 | 0 | 0 | 1 | 1 | 0 | 1 | CP080287 |  |
| **Paer12** | 38 | 33 | N | 50 | 0.03 | 0 | 1.4 | 2 | 0 | 1 | 0 | 1 | 1 | 3 | 0 | 1 | CP080286 | Heat-sensitive; reduced agar melting temp |
| **Paer13** | 23 | 67 | N | 48 | 0.25 | 0 | 0.8 | 2 | 1 | 2 | 1 | 1 | 0 | 3 | 0 | 1 | CP089068 |  |
| **Paer14** | 37 | 34 | N | 77 | 0.12 | 0 | 0.7 | 2 | 3 | 1 | 3 | 1 | 2 | 0 | 2 | 2 | CP080285 |  |
| Paer15 | 34 | 49 | N | 48 | 0.01 | 0 | 1.6 | 0 | 0 | 0 | 1 | 0 | 0 | 0 | 0 |  |  |  |
| **Paer16** | 22 | 78 | N | 117 | 0.09 | 0 | 0.7 | 1 | 3 | 3 | 2 | 0 | 2 | 3 | 3 | 2 | CP080282-CP080284 | Not deposited with BEI Resources |
| **Paer17** | 12 | 49 | N | 25 | 0.06 | 4.7 | 3.8 | 3 | 0 | 0 | 0 | 1 | 2 | 0 | 0 | 3 | CP080281 |  |
| Paer18 | 19 | 60 | N | 89 | 0.06 | 0 | 0.6 | 1 | 0 | 3 | 0 | 0 | 0 | 0 | 0 |  |  |  |
| **Paer19** | 12 | 55 | N | 68 | 0.45 | 0.4 | 1.6 | 2 | 0 | 0 | 0 | 1 | 0 | 0 | 0 | 1 | CP089067 |  |
| **Paer20** | 23 | 46 | N | 63 | 0.12 | 0.7 | 1.5 | 1 | 0 | 0 | 3 | 0 | 2 | 2 | 2 | 2 | CP080280 |  |
| Paer21 | 29 | 36 | N | 80 | 0.04 | 0.4 | 0.7 | 0 | 3 | 3 | 1 | 0 | 2 | 3 | 2 |  |  |  |
| Paer22 | 18 | 90 | Y | 41 | 0.14 | 0.3 | 2.2 | 3 | 0 | 0 | 0 | 1 | 0 | 1 | 0 |  |  |  |
| Paer23 | 10 | 35 | N | 76 | 0.49 | 0.6 | 1.7 | 3 | 0 | 0 | 0 | 1 | 0 | 0 | 0 |  |  |  |
| **Paer24** | 19 | 78 | Y | 41 | 0.26 | 0.8 | 1.6 | 3 | 0 | 0 | 1 | 0 | 0 | 0 | 0 | 1 |  |  |
| **Paer25** | 31 | 55 | Y | 33 | 0.06 | 0.6 | 1.9 | 0 | 0 | 0 | 0 | 0 | 0 | 0 | 0 | 2 | CP097575 |  |
| Paer26 | 12 | 68 | N | 43 | 0.15 | 3.9 | 1.9 | 3 | 0 | 0 | 0 | 1 | 0 | 0 | 0 |  |  |  |
| Paer27 | 18 | 71 | N | 58 | 0.07 | 2.8 | 2.8 | 3 | 0 | 0 | 0 | 1 | 1 | 2 | 0 |  |  |  |
| Paer28 | 25 | 69 | Y | 45 | 1.08 | 1.6 | 2.1 | 3 | 0 | 0 | 0 | 1 | 0 | 0 | 0 |  |  |  |
| Paer29 | 50 | 41 | Y | 74 | 0.03 | 0.3 | 1.7 | 2 | 0 | 1 | 1 | 0 | 1 | 3 | 0 |  |  |  |
| Paer30 | 25 | 42 | N | 74 | 0.06 | 1 | 1.7 | 1 | 3 | 3 | 0 | 0 | 2 | 3 | 2 |  |  |  |
| Paer31 | 3 | N/A | N | 41 | 0.16 | 5 | 0.9 | 3 | 0 | 0 | 0 | 1 | 0 | 0 | 0 |  |  |  |
| Paer32 | 19 | 41 | N | 51 | 0.51 | 0 | 1.1 | 3 | 0 | 0 | 1 | 1 | 0 | 0 | 2 |  |  |  |
| Paer33 | 22 | 78 | N | 87 | 0.12 | 0 | 1.3 | 3 | 3 | 3 | 3 | 0 | 2 | 2 | 3 |  |  |  |
| **Paer34** | 3 | N/A | N | 42 | 0.13 | 0 | 2.2 | 3 | 0 | 0 | 0 | 1 | 0 | 0 | 1 | 3 | CP089065, CP089066 |  |
| Paer35 | 3 | N/A | N | 35 | 0.45 | 5.2 | 1.3 | 3 | 0 | 0 | 0 | 1 | 0 | 0 | 1 |  | CP089064 |  |
| Paer36 | 12 | 55 | N | 30 | 0.6 | 3.3 | 1.5 | 3 | 0 | 0 | 0 | 1 | 0 | 0 | 0 |  |  |  |
| **Paer37** | 20 | 72 | Y | 83 | 0.43 | 2.1 | 3.5 | 3 | 0 | 0 | 0 | 1 | 0 | 0 | 2 | 1 | CP089063 |  |
| **Paer38** | 12 | 68 | Y | 100 | 0.09 | 4.4 | 1.8 | 3 | 0 | 0 | 0 | 0 | 0 | 0 | 1 | 2 | CP089062 |  |
| Paer40 | 18 | 78 | Y | 52 | 0.58 | 0.4 | 3.2 | 3 | 0 | 0 | 0 | 1 | 0 | 0 | 1 |  |  |  |
| **Paer41** | 1 | N/A | N | 29 | 0.12 | 0 | 1.8 | 3 | 0 | 0 | 0 | 1 | 0 | 0 | 0 | 3 | CP089061 |  |
| Paer42 | 18 | 90 | Y | 37 | 0.24 | 0 | 3.3 | 3 | 0 | 0 | 0 | 1 | 0 | 1 | 1 |  |  |  |
| Paer43 | 9 | 35 | N | 81 | 0.81 | 0.5 | 1.2 | 3 | 0 | 0 | 0 | 4 | 0 | 0 | 1 |  |  |  |
| Paer44 | 25 | 27 | Y | 45 | 0.11 | 3.3 | 1.2 | 3 | 0 | 0 | 0 | 1 | 0 | 0 | 0 |  |  |  |
| Paer45 | 28 | 36 | N | 88 | 0.11 | 0.2 | 1.3 | 0 | 3 | 3 | 1 | 0 | 2 | 3 | 2 |  |  |  |
| Paer46 | 2 | N/A | N | 38 | 0.13 | 0 | 3.8 | 3 | 0 | 0 | 0 | 1 | 0 | 0 | 0 |  |  |  |
| **Paer47** | 26 | 67 | Y | 92 | 0.19 | 2.8 | 1.4 | 3 | 0 | 0 | 2 | 1 | 0 | 0 | 1 | 1 |  |  |
| Paer48 | 8 | 73 | N | 36 | 0.18 | 0 | 5.2 | 3 | 0 | 0 | 0 | 1 | 0 | 0 | 1 |  |  |  |
| Paer49 | 2 | N/A | N | 41 | 0.13 | 0 | 3.6 | 3 | 0 | 0 | 0 | 1 | 0 | 0 | 1 |  |  |  |
| Paer50 | 1 | N/A | N | 32 | 0.07 | 0 | 3.9 | 3 | 0 | 0 | 0 | 1 | 0 | 0 | 0 |  |  |  |

**Table 3.** Alignment of murine endpoints in the agar-bead Pseudomonas aeruginosa model with human cystic fibrosis (CF) chronic P. aeruginosa lung disease *Human values are order-of-magnitude anchors drawn mainly from sputum (some from BAL) and vary 10–100-fold across studies by age, sample type and assay platform; murine values are from BAL fluid (BALF), lung lysate or whole-lung homogenate. Direct numerical comparison is not valid. “Alignment weight” is the weight assigned to each endpoint when scoring the murine models against human disease (HIGH, MODERATE, LOW, EXCLUDE)*.

| **Domain / murine endpoint** | **Human CF comparator (P. aeruginosa-infected unless stated)** | **Behavior in the murine model** | **Alignment weight** | **Refs** |
|---|---|---|---|---|
| **Sustained bacterial infection** |  |  |  |  |
| **Whole-lung CFU (DPI 21–28)** | Sputum 10<sup>6</sup>–10<sup>9</sup> CFU/mL (median log<sub>10</sub> ≈ 6.52 when stable); 10<sup>8</sup>–10<sup>9</sup> in exacerbations. Defining feature is persistence over months to years. Antibiotic response benchmark: ~1–2 log<sub>10</sub> decrease after IV therapy. | Whole-lung homogenate CFU. Target: sustained CFU above the 10<sup>2</sup> limit of detection at DPI 21 and 28. Human-aligned range ≈ log<sub>10</sub> 4–7 CFU/lung. βENaC-Tg + Paer14 + agar is the only model in which every animal stays above detection to DPI 28. | **HIGH** | 1–5 |
| **Airway inflammatory cells (BAL)** |  |  |  |  |
| **Neutrophils (number and %)** | Sputum 6.3 × 10<sup>6</sup>/g (IQR 3.5–12.7 × 10<sup>6</sup>), ~96% of leukocytes. Pediatric BAL: log<sub>10</sub> 5.6 ± 0.7 cells/mL, 49.3 ± 25.9% PMN. Neutrophilia persists after antibiotics. | Dominant discriminating endpoint. In WT mice neutrophils peak at DPI 7 and decline; the βENaC-Tg background sustains neutrophilia better. | **HIGH** | 6–10 |
| **Lymphocytes / BALT** | Sputum median ~0% (floor effect of method, not true zero). BALT and peribronchial lymphoid aggregates are established in CF explants. | BALT is a prespecified success criterion; most strains elevated vs sterile-bead controls. | **MODERATE** | 9, 11, 12 |
| **Total BAL cells** | ~5–10 × 10<sup>6</sup>/mL (surrogate). | Total BAL cell number declines over the study. | **MODERATE** | — |
| **Macrophages** | ~3.3% of sputum leukocytes (displaced by neutrophils). | Relative fraction rises as neutrophils decline. | **LOW** | 9 |
| **Eosinophils** | ~0.3%; CF is not eosinophilic at baseline. | Eosinophilic crystalline pneumonia in βENaC-Tg mice is a murine-only phenotype. | **EXCLUDE** | 9 |
| **Soluble inflammatory mediators (BALF)** |  |  |  |  |
| **KC (CXCL1) and MIP-2 (CXCL2)** | Benchmark is IL-8: ~6,100–7,300 pg/mL adult stable sputum (7.3 ± 0.6 ng/mL chronic Pa); median ~50,000 pg/mL pediatric; Pa-negative ~2,800–3,700 pg/mL. Assay variability up to 1000-fold across platforms. GROα is undetectable in 84% of CF sputum, so IL-8 is the sole reliable benchmark. | Both peak at DPI 7 and return to baseline (acute-only). Score against the single IL-8 reference; do not double-count. | **HIGH (acute signal only)** | 5, 8, 13–17 |
| **TNF-α** | ~30–75 pg/mL adult; ~450 pg/mL pediatric (not pathogen-stratified). | Elevated at DPI 7; more sustained in βENaC-Tg than WT. | **HIGH** | 8, 15, 16, 20 |
| **IL-1β** | ~18,800 pg/mL (mixed CF population). Tracks S. aureus load (r = 0.61), not Pa load. | Acute elevation at DPI 7. | **MODERATE** | 18, 19 |
| **IL-17A** | ~19.0 pg/mL (chronic Pa, n = 8); raised vs healthy controls, not different by Pa status. | Among the better-performing cytokines across runs; acute elevation. | **MODERATE** | 21 |
| **IL-6** | ~30–65 pg/mL; low relative to other markers. | Not a chronic-phase marker in either species. | **LOW** | 8, 22, 23 |
| **MIP-1α (CCL3)** | ~5 pg/mL (preschool BAL, mixed); no adult or Pa-specific data. | Acute elevation only. | **LOW** | 23 |
| **IL-1α** | ~450 pg/mL (general CF baseline). | Indistinguishable from controls in Pa-infected mice. | **EXCLUDE** | 18 |
| **Free neutrophil elastase (not measured)** | ~3–30 µg/mL (stable sputum). Best-supported sputum biomarker for CF trials; Pa load correlates with NE. | Not in the murine panel. Proposed addition (NE activity, or MMP-8 as surrogate). | **N/A (future)** | 16, 19, 24 |
| **Tissue injury and remodeling markers** |  |  |  |  |
| **MMP-9 (BALF)** | Infected BAL (AREST-CF) median 1,406 vs 465.7 ng/mL uninfected; pediatric sputum ~3,200–6,300 ng/mL. Activated by free NE. | Reaches credit in BALF; sustained in CF and βENaC-Tg backgrounds. Lysate values less informative. | **HIGH (BALF); MODERATE (lysate)** | 8, 25 |
| **Total TGF-β1 (BALF)** | 173.8 ± 24.0 pg/mL (Pa-positive adult sputum) vs 84.5 ± 11.7 (Pa-negative). | More sustained in CF and βENaC-Tg than WT. | **HIGH** | 13, 37 |
| **Active TGF-β1** | No absolute human concentration (reported as active/total ratio). | High variability, reduced dynamic range; below detection in BALF. | **LOW** | 26 |
| **Total protein (BALF)** | 4.78 ± 2.56 vs 1.72 ± 0.98 mg/mL in healthy controls (~2.8×). | No robust signal; excluded from panel. | **EXCLUDE** | 27 |
| **GAGs (lung lysate)** | No quantitative human sputum/BAL data; sputum hyaluronan reduced ~65% vs non-CF. | Inconclusive. | **EXCLUDE** | 28, 29 |
| **Histopathology and function (qualitative human comparison: explants and autopsy)** |  |  |  |  |
| **Bacterial localization** | Luminal aggregates within obstructing mucus plugs; interstitial or intracellular bacteria rare. Alginate-positive microcolonies in mucus. | MAJOR MISMATCH: bacteria frequently invade the interstitium and form abscesses. Agar beads do reproduce alginate-positive microcolonies. Recommend explicit scoring (Gram stain or FISH). | **Not weighted (mismatch)** | 30–32 |
| **Airway/peribronchial inflammation** | Mixed acute and chronic infiltrate (neutrophils, lymphocytes, plasma cells, histiocytes); present from infancy. | Intraluminal and peribronchial, predominantly neutrophilic/monocytic, patchy and focal around beads. | **MODERATE** | 11, 33, 34 |
| **Mucus plugging** | Near-universal mucopurulent plugging. | Spontaneous in βENaC-Tg only; infection did not worsen mucus obstruction. Not scored. | **LOW** | 11, 35 |
| **Collagen / fibrosis** | Peribronchial fibrosis over decades. | Picrosirius red showed collagen attenuation around inflamed airways (opposite direction to human fibrosis). | **LOW** | 11, 33 |
| **Bronchiectasis** | Present in essentially all CF lungs. | Not achievable in a ~1-month protocol (TIMESCALE MISMATCH). | **Not modeled** | 11, 36 |
| **Submucosal glands** | Gland changes in CF airways. | Mice lack submucosal glands below the proximal trachea (fixed species difference). | **Not modelable** | 37 |
| **Weight loss (health status)** | Weight loss and failure to thrive in exacerbations; not quantified comparably. | Body-weight change after infection (functional readout). | **LOW** | — |

Abbreviations: BAL(F), bronchoalveolar lavage (fluid); BALT, bronchus-associated lymphoid tissue; CFU, colony-forming units; DPI, days post-infection; FISH, fluorescence in situ hybridization; NE, neutrophil elastase; PMN, polymorphonuclear neutrophils; Pa, P. aeruginosa; Sa, S. aureus; TGF, transforming growth factor.
Human endpoints for bronchiectasis, gland hypertrophy and fibrosis accumulate over years to decades, whereas the mouse protocol tests acute-to-subacute biology over 28 days. P. aeruginosa and S. aureus co-infection is common in people with CF, so “Pa-only” human cohorts are themselves somewhat artificial groupings (ref. 1).

Latent class analysis (LCA) of the phenotypic data identified three groups among the classified isolates (**Figure 1**). Mutation frequency, biofilm formation, multidrug resistance (MDR), twitching motility, and pyoverdine production were among the most discriminating measured traits (**Figure 1B**). The classes were interpreted in the context of phenotypic changes commonly associated with adaptation during CF airway infection. Unassigned isolates are shown separately in the heatmap (**Figure 1A**).

**Figure 1.**
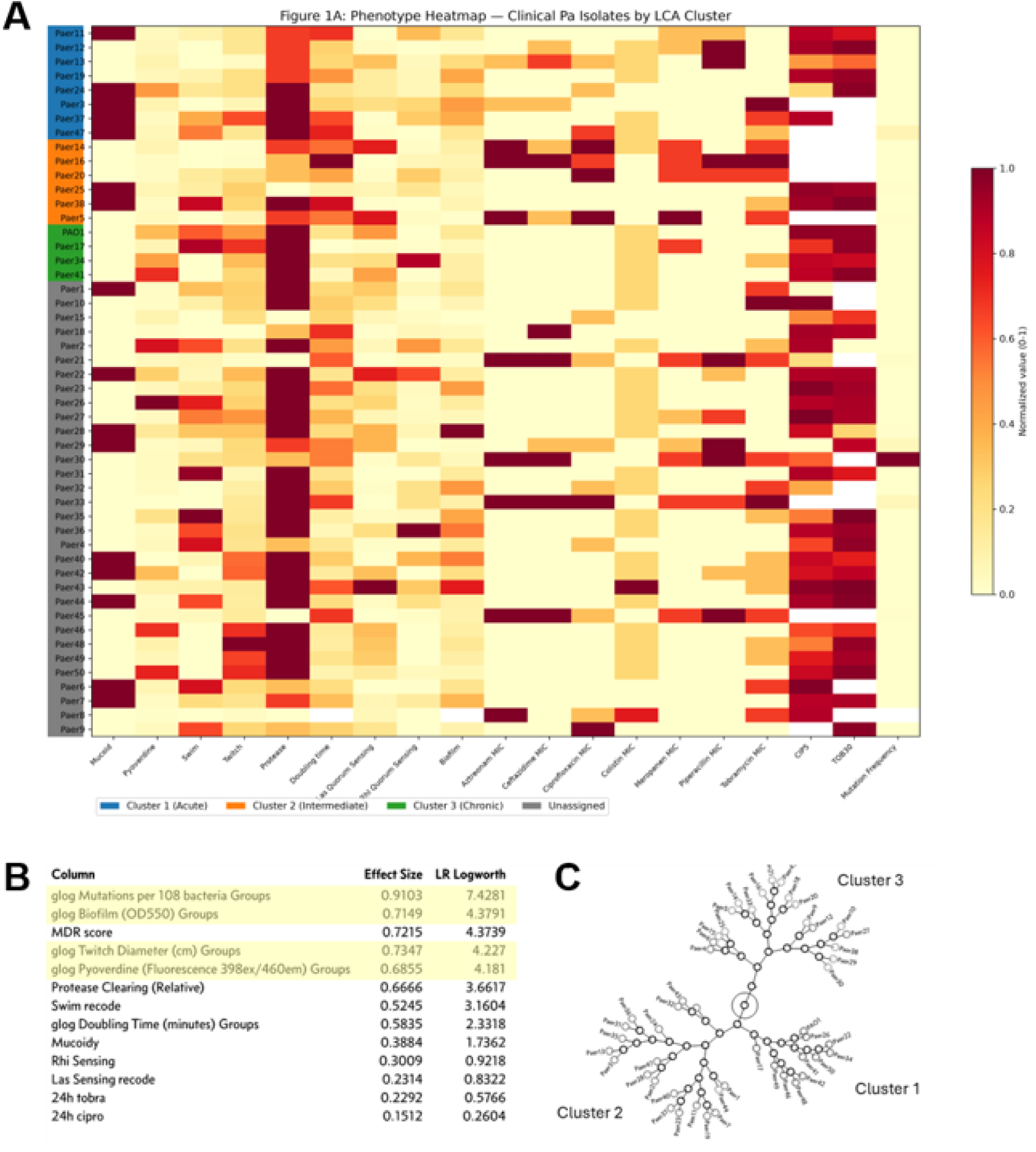
Phenotypic profiling and latent class analysis (LCA) of clinical Pa isolates. (A) Heatmap of phenotypic measurements, normalized within traits, with class assignments indicated alongside the heatmap; gray denotes unassigned isolates. (B) Effect sizes and likelihood-ratio statistics for phenotypic variables. (C) Unsupervised clustering dendrogram.

Available clinical metadata revealed variation in percent-predicted FEV1 and patient age at isolation across the phenotypic groups (**Figure 2A–B**). Clinical comparisons were limited by the small number of observations, particularly for Cluster 3, and should be considered exploratory. The phenotypic profiles are further illustrated in **Figure 2C**.

**Figure 2.**
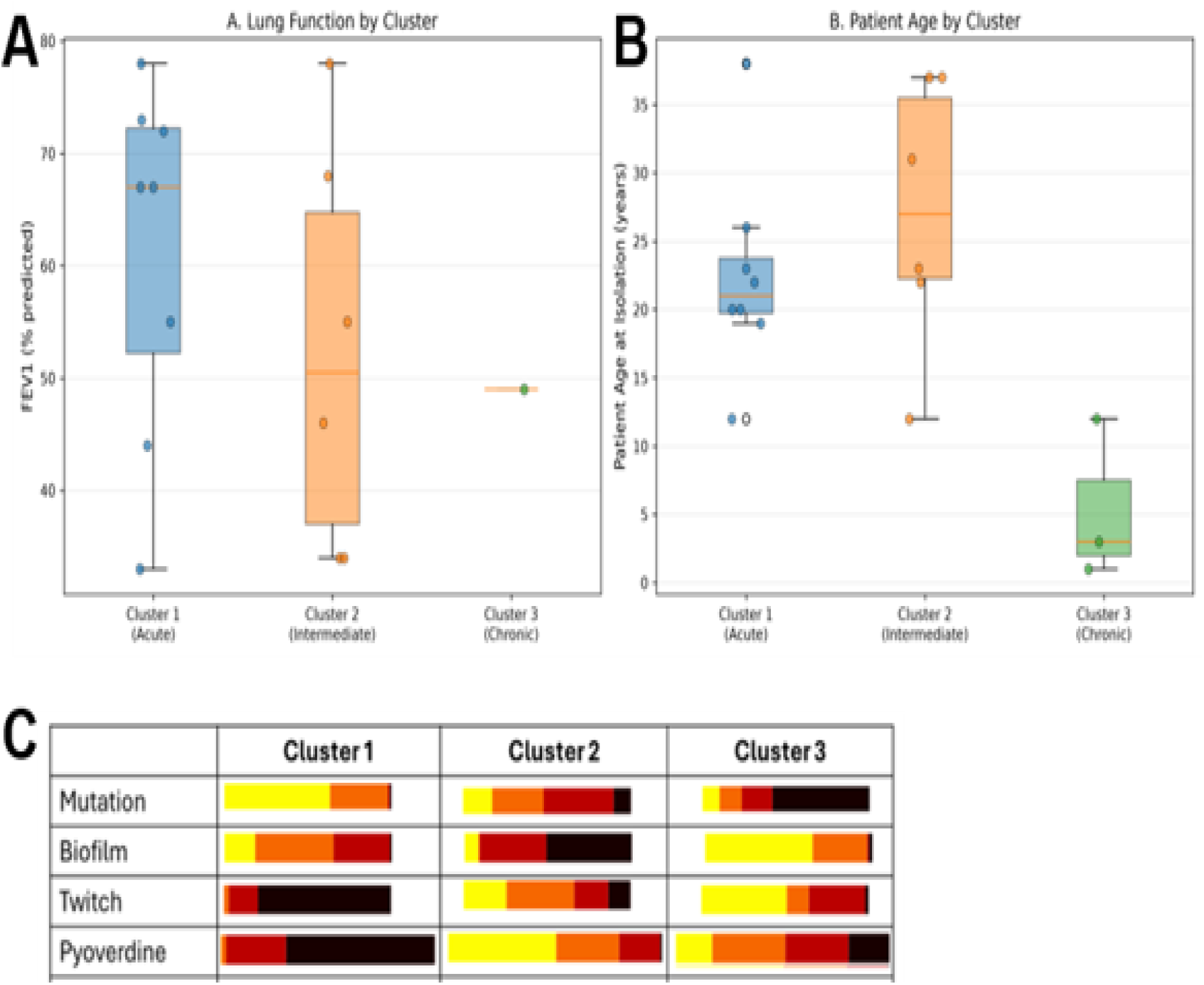
Clinical metadata and phenotypic profiles by class. (A) Percent-predicted FEV1 at isolation. (B) Patient age at isolation. (C) Distribution of selected phenotypic traits across the three classes. Clinical data are shown for the isolates with available measurements.

### Seven-day screening reveals cluster- and host-dependent infection outcomes

To assess whether bacterial phenotypic classes were associated with infection outcomes *in vivo*, we performed 7-day infection studies using representative isolates in WT, CF, and βENaC-Tg mice (**Figure 3A**). The agar-bead screening studies revealed marked variation in survival and lung bacterial burden at 7 days post-infection (DPI7) across isolates (**Figure 3B–C**). As grouped in **Figure 3**, PAO1 and Cluster 1 isolates frequently produced either rapid clearance or acute illness with high mortality, whereas several isolates in Clusters 2 and 3 established infection with lower mortality. These observations support an association between bacterial phenotypic class and the ability to establish infection without acute lethality. The outcome for individual isolates also differed across host backgrounds. Selected isolates were advanced to 28-day studies, with substitutions for combinations that performed poorly in the preliminary screens. Paer14 was evaluated in both matrices across all three host backgrounds.

**Figure 3.**
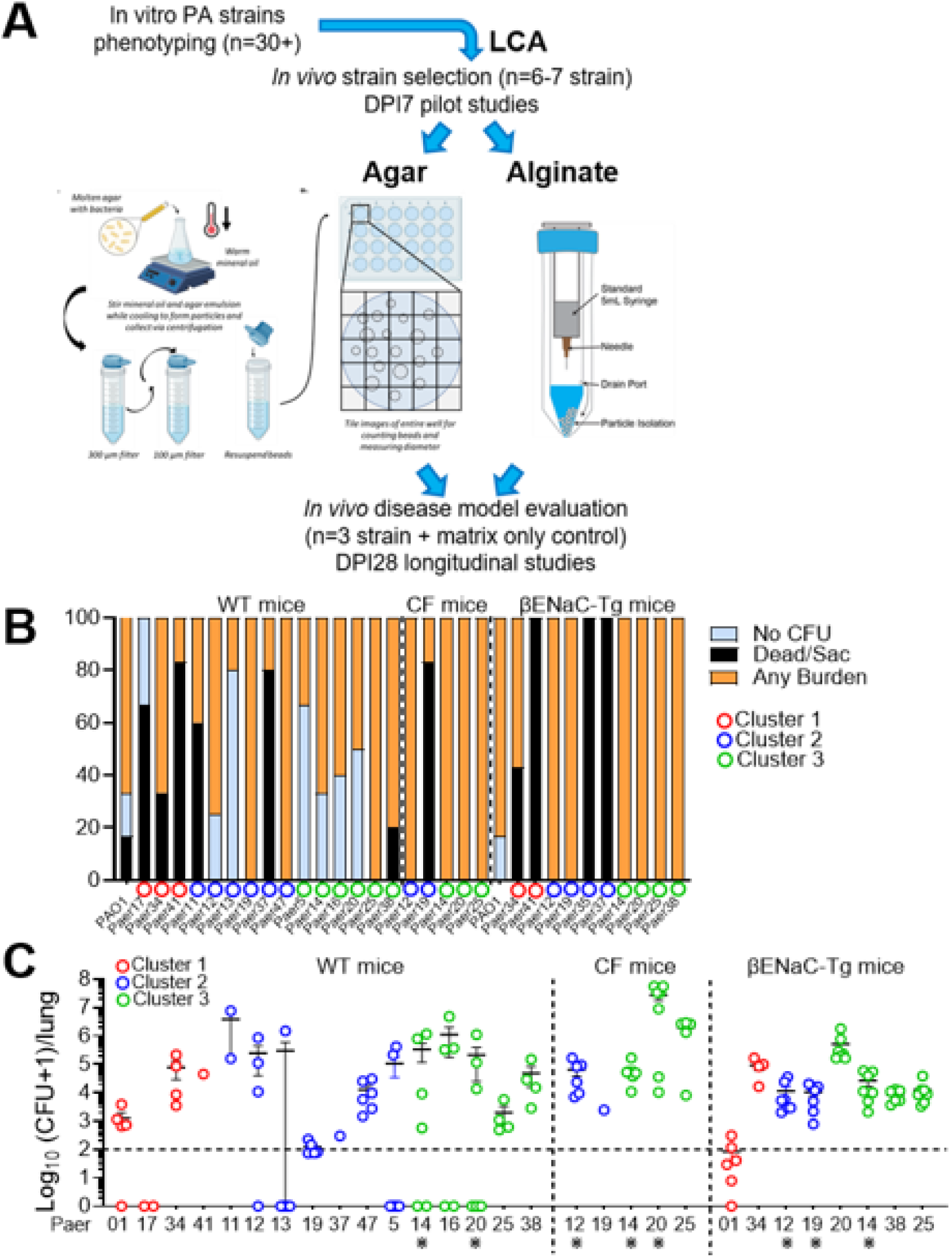
Experimental design and seven-day screening outcomes. (A) Study design. (B) Proportion of mice with no detectable lung CFU, death or humane euthanasia, or detectable lung bacterial burden at DPI7. (C) Lung CFU at DPI7 by isolate and host background. Colors indicate the phenotypic classes as plotted. Group sizes: n = 6 for WT and CF mice and n = 7 for βENaC-Tg mice. Missing observations reflect animals that did not survive to DPI7. The dashed line indicates the detection threshold shown for this screen. Asterisks denote isolates selected for the 28-day studies.

### Longitudinal analysis of lung bacterial burden reveals strain-dependent persistence through 28 days

The 28-day studies were designed to capture the onset and progression of chronic bacterial colonization in the various model combinations described above. Briefly, for each clinical isolate/matrix combination tested, Pa-laden (enough to infect 64 mice) and sterile beads (enough to infect 48 mice) were prepared to infect cohorts of WT, CF and βENaC-Tg mice. At DPI7, DPI14, DPI21, and DPI28, groups of mice were euthanized for measurement of bacterial burden in the lung and spleen (CFU, n=6 infected or n=4 sterile beads mice/group), bronchoalveolar lavage (BAL, n=6 or n=4 sterile beads/group), and histopathology (n=4/group).

Lung bacterial burden declined progressively from DPI7 through DPI28 across most strain/genotype/matrix combinations, but the rate and extent of clearance were highly strain-dependent (**Figure 4**). Paer14 and Paer12 were the most persistent, maintaining detectable CFU in the majority of mice through DPI21 and, for some combinations, DPI28. Some combinations, particularly Paer12 in alginate, showed more rapid clearance. Notably, WT and CF mice did not exhibit large differences in bacterial persistence, suggesting that CFTR genotype alone did not explain differences in Pa infection chronicity in this model system. Overall, bacterial burden declined more slowly in βENaC-Tg mice than in WT or CF mice, and a greater proportion of βENaC-Tg mice retained detectable lung bacteria at DPI28 (**Figure 4C** and F). Paer14/agar in βENaC-Tg mice was the only combination for which all mice sampled at DPI28 had detectable lung CFU. Bacterial burden appeared lower but more stable over time if Pa was embedded in agar compared to alginate, particularly in βENaC-Tg mice.

**Figure 4.**
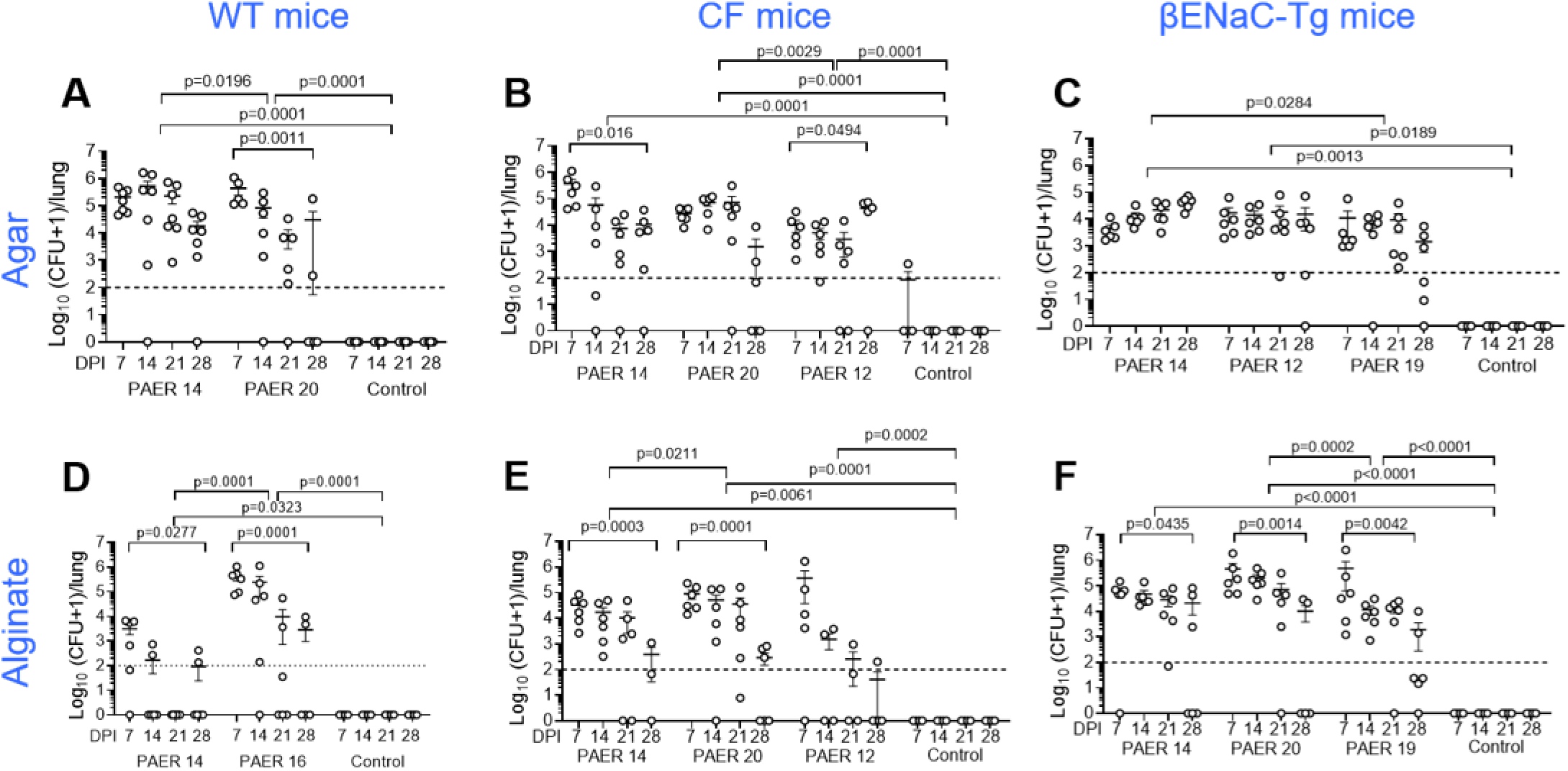
Longitudinal analysis of lung bacterial burden across Pa strains, matrices, and hosts. A-C) Bacterial burden of mice infected with Pa isolates embedded in agar. D–F) Bacterial burden of mice infected with Pa isolates embedded in alginate.

### Chronic lung Pa infection elicits conserved inflammatory response patterns across strains, matrices, and hosts

The inflammatory response to chronic Pa infection followed common kinetic patterns across all combinations. Neutrophil infiltration peaked at DPI7 and declined over time, though several strain/matrix combinations maintained significantly elevated neutrophils relative to sterile-bead controls through DPI28 (**Figure 5**). Lymphocyte infiltration was more sustained, with counts remaining elevated across multiple time points and consistent with continued adaptive immune engagement (**Figure 6**). BAL macrophage/monocytes were mildly impacted and only in some strain/matrix/host combinations during the earlier phases of infection, but largely normalized at later time points (**Supplementary Figure 1**). Eosinophils were not detected in the BAL of WT mice but were sporadically detected in CF mice challenged with alginate-embedded strains and in βENaC-Tg mice (**Supplementary Figure 2**), possibly reflecting eosinophilic crystalline pneumonia observed in the parallel histopathology cohorts. Cytokines and chemokine concentrations in BAL fluid (BALF) largely followed the features of recruited inflammatory cells with the neutrophil chemoattractants KC (CXCL1) and MIP-2 (CXCL2) tracking neutrophil infiltrate and were consistently elevated in infected WT and CF mice (**Figure 7**). Surprisingly, KC (CXCL1) concentrations in βENaC-Tg mice increased only modestly upon infection and were occasionally lower than in controls, suggesting that baseline chronic inflammation caused by static airway mucus may influence the chemokine response to infection in these mice. IL-17 was uniquely upregulated at early time points in βENaC-Tg mice (**Supplementary Figure 3**). Cytokine associated with acute response to infection, i.e., IL-6 , TNFα (**Supplementary Figure 4**) and MIP-1α (not shown), were expectedly only transiently elevated at DPI7 and returned to baseline thereafter, limiting their usefulness as markers of chronic infection. IL-1α and IL-1β were largely indistinguishable from controls at all time points (not shown). Inflammatory responses varied across individual strain, matrix, and host combinations; the aggregate comparison is presented below.

**Figure 5.**
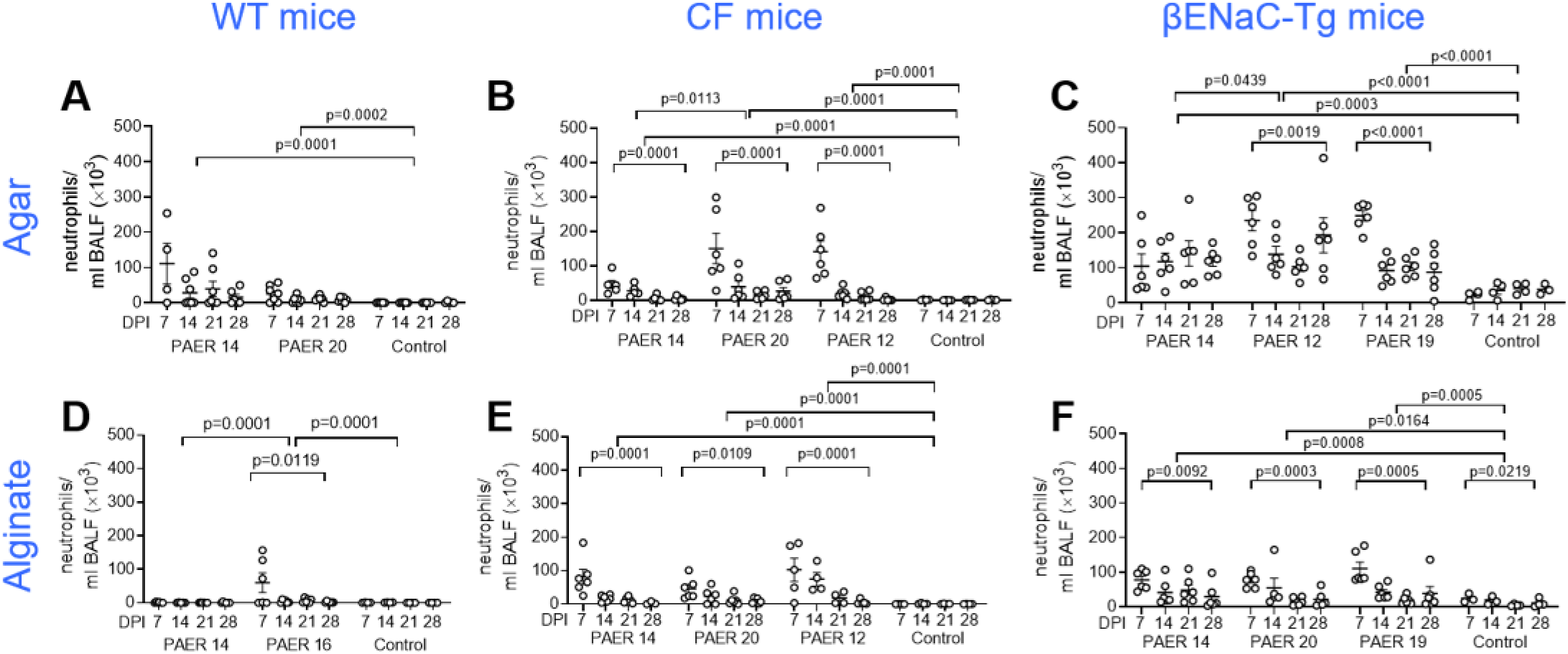
Longitudinal analysis of BAL neutrophils across Pa strains, matrices, and hosts. A-C) Lung neutrophilia in mice infected with Pa isolates embedded in agar. D–F) Lung neutrophilia in mice infected with Pa isolates embedded in alginate.

**Figure 6.**
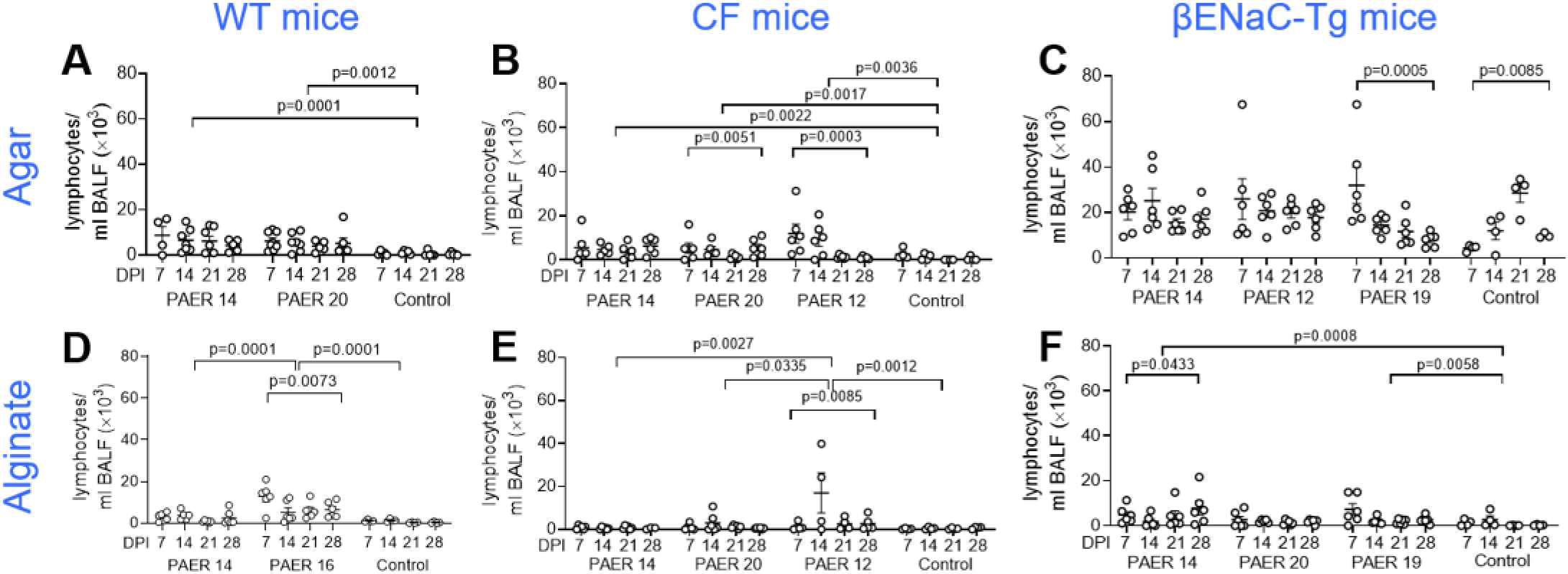
Longitudinal analysis of BAL lymphocytes across Pa strains, matrices, and hosts. A-C) BAL lymphocytes in mice infected with Pa isolates embedded in agar. D–F) BAL lymphocytes in mice infected with Pa isolates embedded in alginate.

**Figure 7.**
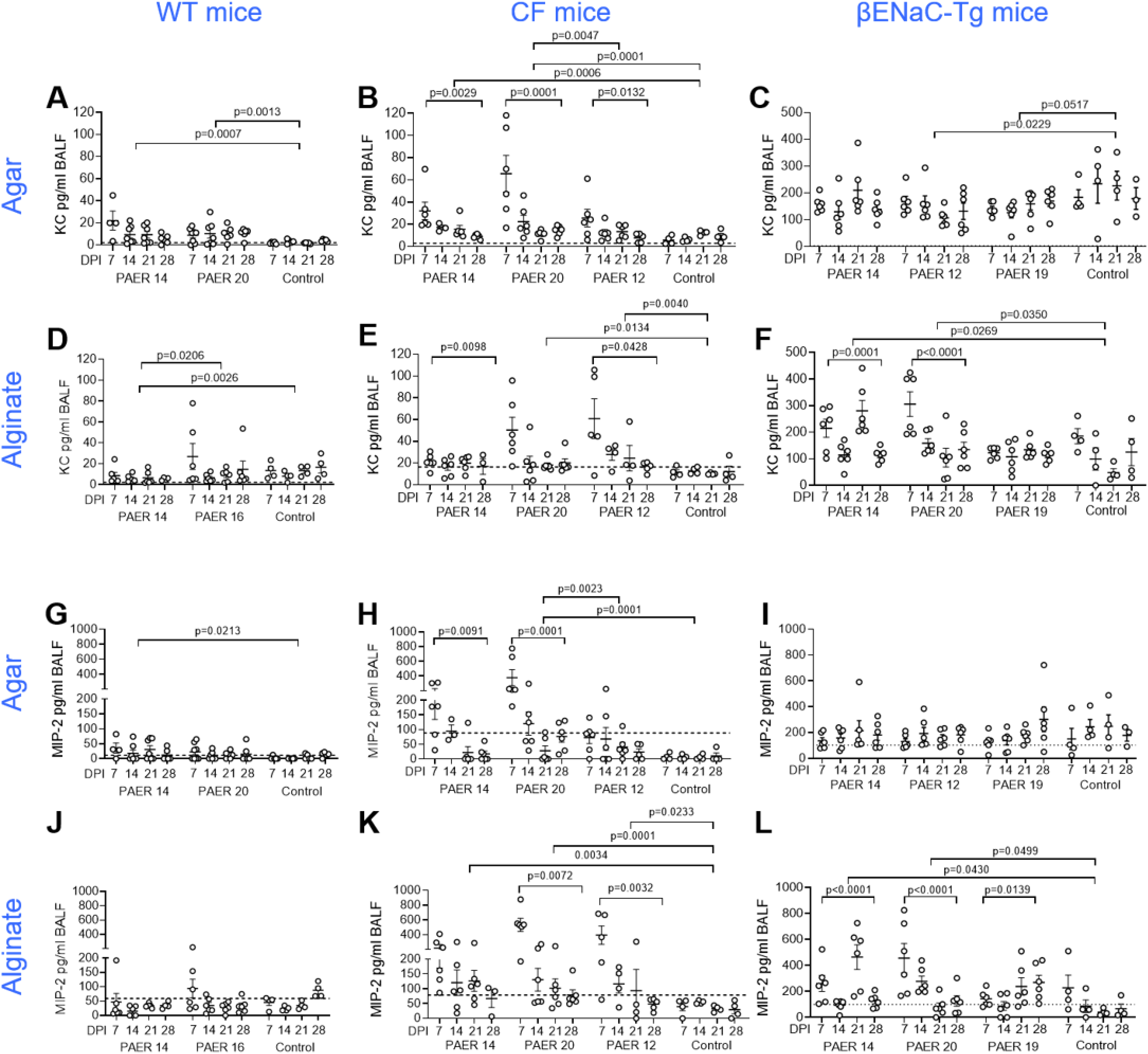
Longitudinal analysis of neutrophil chemoattractants in BAL fluid across Pa strains, matrices, and hosts. A-F) KC (CXCL1) levels in mice infected with Pa isolates embedded in agar and alginate. G-L) MIP-2 levels in mice infected with Pa isolates embedded in agar and alginate.

Among markers of remodeling, MMP-9 in BALF was the most robust readout, with elevated levels sustained across time points in infected mice, particularly in CF and βENaC-Tg backgrounds (**Figure 8A-F**). Active TGFβ in BALF was elevated at early time points and especially in CF mice (**Figure 8G-L**). The levels of these and other analytes (i.e., total TGFβ and glycosaminoglycans) measured in lung lysates were either below the lower limit of detection or did not show infection-dependent changes (not shown).

**Figure 8.**
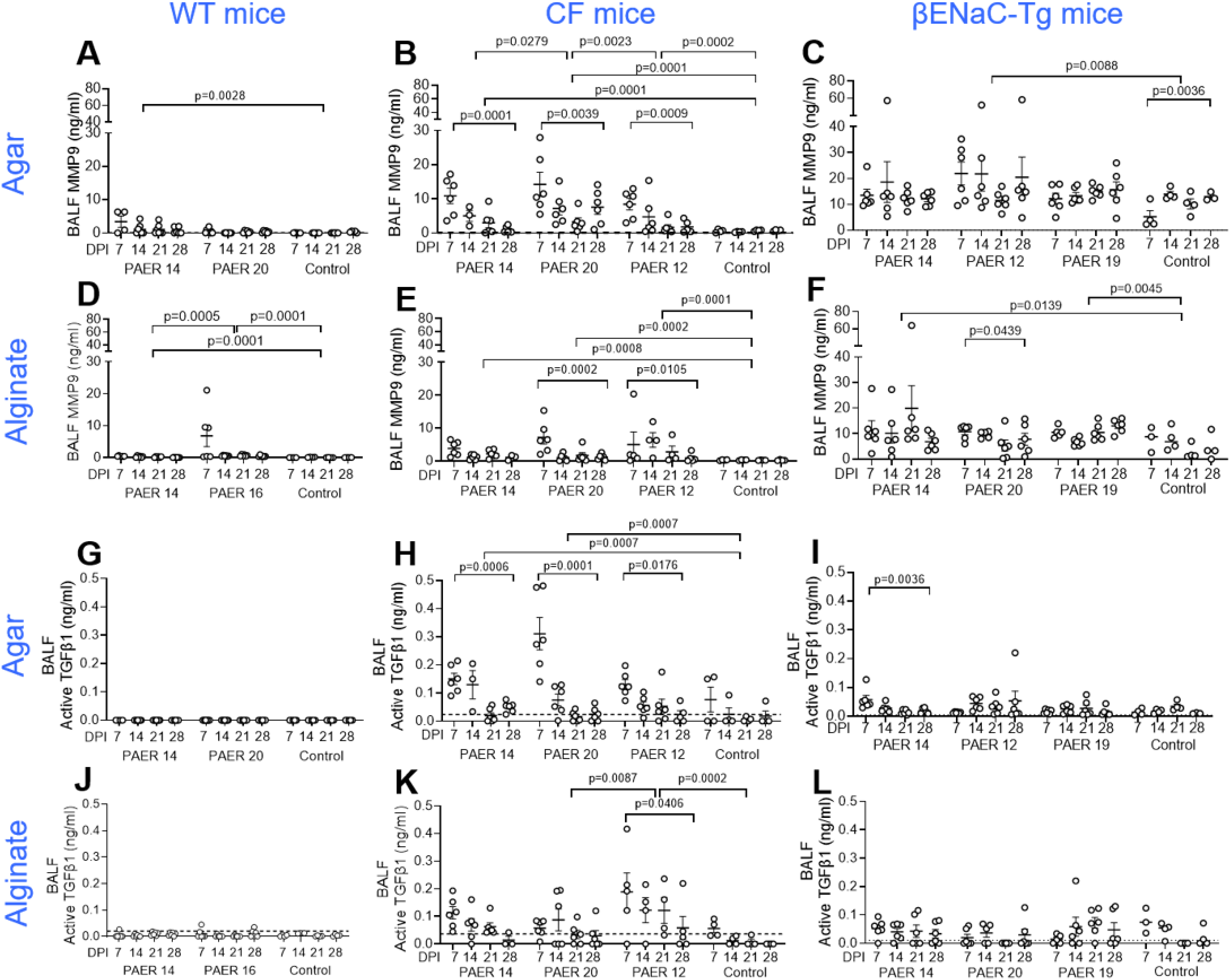
Remodeling markers. A-F) BALF MMP-9 and G-L) BALF active TGFβ1 in mice infected with Pa isolates embedded in agar (A-C, G-I) or alginate (D-F, J-L).

### Histopathology reveals sustained muco-inflammatory lung disease

Semi-quantitative histopathological scoring was performed across all model combinations to assess the severity and specific features of infection-associated lung pathology. To overcome the challenge of heterogeneous distribution of bacteria-laden beads, mouse lungs were harvested together with the whole thoracic content (thymus, esophagus, heart) to minimize tissue damage upon collection, immersion-fixed to prevent dislodging of airway luminal content and embedded to maximize detection of the main stem bronchus in all five lobes (i.e., left, right upper, right middle, right lower, and auxiliary/cardiac). Sections stained with Hematoxylin and eosin (H&E) and Alcian blue-periodic acid Schiff (AB-PAS for glycoconjugates) were used to assign a semiquantitative histopathology score to each mouse, based on the histology score of each lung lobe. Most Pa-infected mice exhibited histology scores higher than mice administered sterile beads, and for certain strain/matrix combinations (particularly Paer14 and Paer20 in agar beads) pathology was sustained through DPI28. (**Figure 9**). Mice instilled with sterile beads presented low scores associated with no or very mild pathology likely due to irritation caused by exogenous particles in their lungs. βENaC-Tg mice, which already exhibit baseline muco-inflammatory pathology, when infected with Pa-laden beads also exhibited histology scores higher than mice administered sterile beads, and tended to have higher average histology scores than WT mice infected with the same strain/matrix combination. Overall alginate beads produced higher variability at early time points and faster resolution of pathology, consistent with reduced *in vivo* stability.

**Figure 9.**
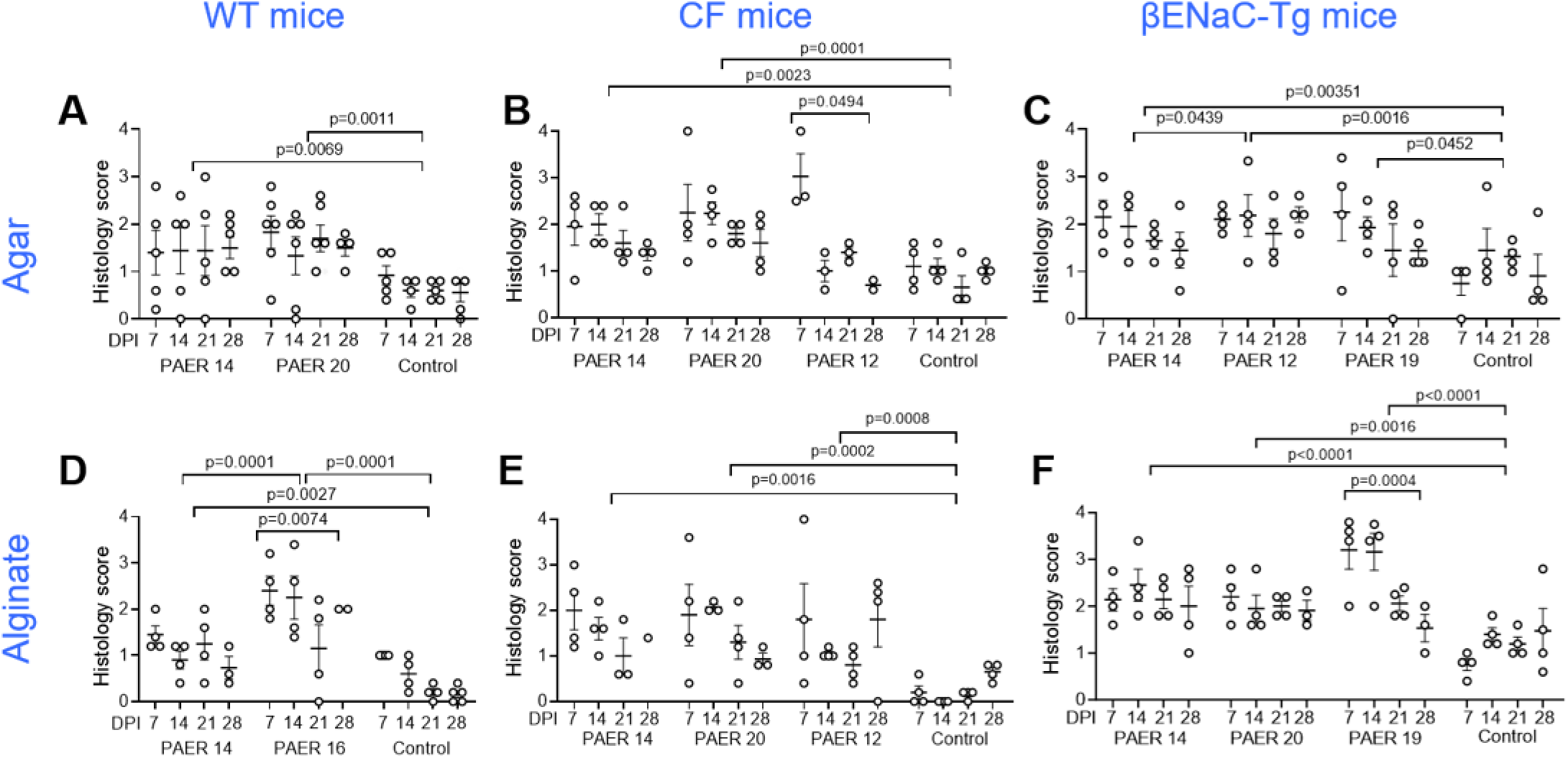
Semi-quantitative histopathology score across Pa strains, matrices, and hosts. A-C) Cumulative histopathology score in mice infected with Pa isolates embedded in agar. D–F) Cumulative histopathology score in mice infected with Pa isolates embedded in alginate.

Qualitatively, the histopathology profile of mice infected with Pa isolates embedded in either agar or alginate reflected airway-centric inflammatory responses characterized by neutrophilic inflammatory infiltration and submucosal accumulation of lymphocytes, consistent with the expected deposition pattern of the agar beads (**Figure 10A-B**). Polymer beads of the expected size were occasionally observed in the histological preparations, and, if Pa-laden, they were surrounded by neutrophils, whereas sterile beads were surrounded by macrophages (**Figure 10C** and **Supplementary Figure 12**). Peri-vascular cuffing and parenchymal consolidation with granulocytes and morphologically-activated macrophages were also observed, although the parenchyma surrounding these focal lesions was notably preserved (**Figure 10D–F**). Pa-infected CF mice exhibited an unusual prevalence of mucous cell metaplasia and airway mucous secretions as compared to uninfected WT and CF mice and Pa-infected WT mice (**Figure 10G–I**). The degree of airway mucus obstruction in βENaC-Tg mice was not worsened by infection, and in some combinations it was actually decreased (**Supplementary Figure 5A-B**) although the basis for this observation remains uncertain. βENaC-Tg mice uniquely presented occasional foci of eosinophilic crystalline pneumonia (**Supplementary Figure 5C**), a lesion previously associated with inflammatory exacerbations in this model [45].

**Figure 10:**
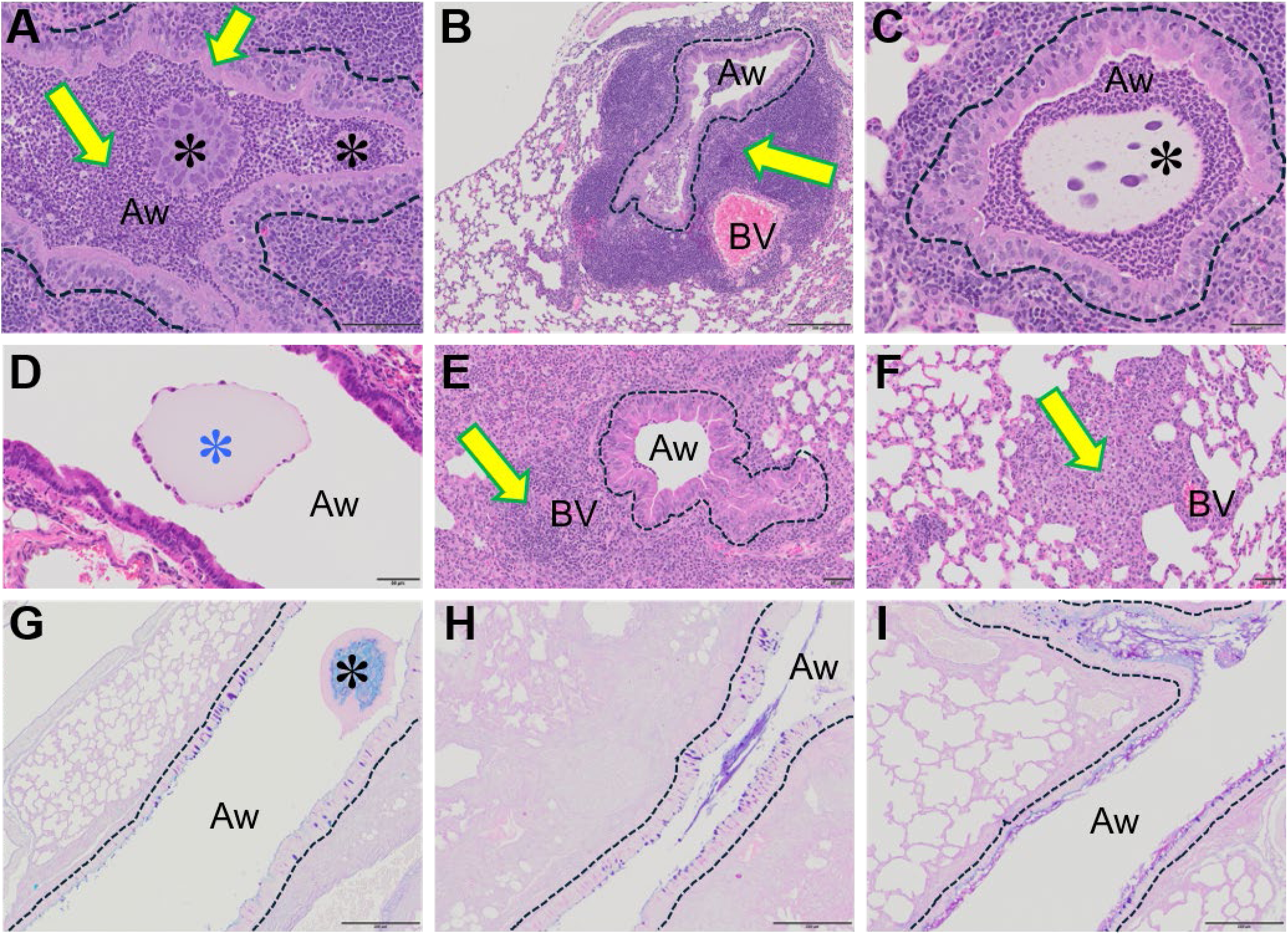
Summary of histopathological findings. Representative images of observed features**. A)** neutrophilic inflammatory infiltration. H&E stain. ✽ = PA-laden beads. Aw = airway. Scale bar = 0.1mm. **B**) Tertiary lymphoid structure developed in the airway submucosa (TLS, yellow arrow). BV = blood vessel. H&E stain. Scale bar = 0.2mm. **C**) PA-laden bead surrounded by neutrophils, exhibiting micro and macro PA colonies. H&E stain. Scale bar = 50 µm. **D**) Sterile bead surrounded by macrophages. ✽ = sterile beads. H&E stain. Scale bar = 50 µm. **E**) Peri-vascular cuffing. H&E stain. Scale bar = 50 µm. **F**) parenchymal consolidation with granulocytes and morphologically-activated macrophages. H&E stain. Scale bar = 50 µm. **G-I**) Mucous cell metaplasia in WT (G), CF (H) and βENaC-Tg (I) main stem bronchus illustrating the presence of increased secretion in the airways of CF mice after PA-infection at DPI7. AB-PAS stain. Scale bar = 0.2mm.

Additional stains, i.e., Picrosirius red (PS), were performed on selected groups to assess the development of additional pathological features, such as alterations in extracellular matrix staining. In Pa/matrix/host combinations generating strong inflammatory response and substantial formation of bronchial-associated tertiary lymphoid structures (TLS), we detected focal attenuations of PS signal in the basal lamina of airways affected by TLS remodeling (**Supplementary Figure 11**), consistent with localized reorganization of the connective tissue supporting the architecture of the affected airways.

### Multivariate analysis for ranking Pa model combinations

To compare the 16 bacterial isolate × matrix × host combinations across multiple outcomes, we integrated group-level measurements of bacterial burden, inflammatory cell counts, soluble inflammatory and remodeling markers, and histopathology from DPI7 to DPI28. We assessed chronicity, concordance with human CF airway inflammatory profiles, informative endpoints and sampling times, relationships among outcomes, and sample-size and resource considerations.

#### Selection of the “optimal model”

To compare chronicity across models, we calculated a composite score based on the area under the control-normalized curve from DPI7 to DPI28, standardized across models. Bacterial burden and neutrophils each contributed 40% of the score, with the remaining 20% distributed among secondary inflammatory and remodeling markers. Confidence intervals were obtained by stratified bootstrap resampling.

Three combinations ranked highest: βENaC/Paer12/agar, βENaC/Paer14/agar, and WT/Paer14/agar (**Figure 11A**). These three combinations remained the highest-ranked across alternative control-reference definitions and weighting schemes (**Supplementary Figure 6**). Agar-based models generally ranked higher than alginate-based models under the tested scoring schemes.

**Figure 11.**
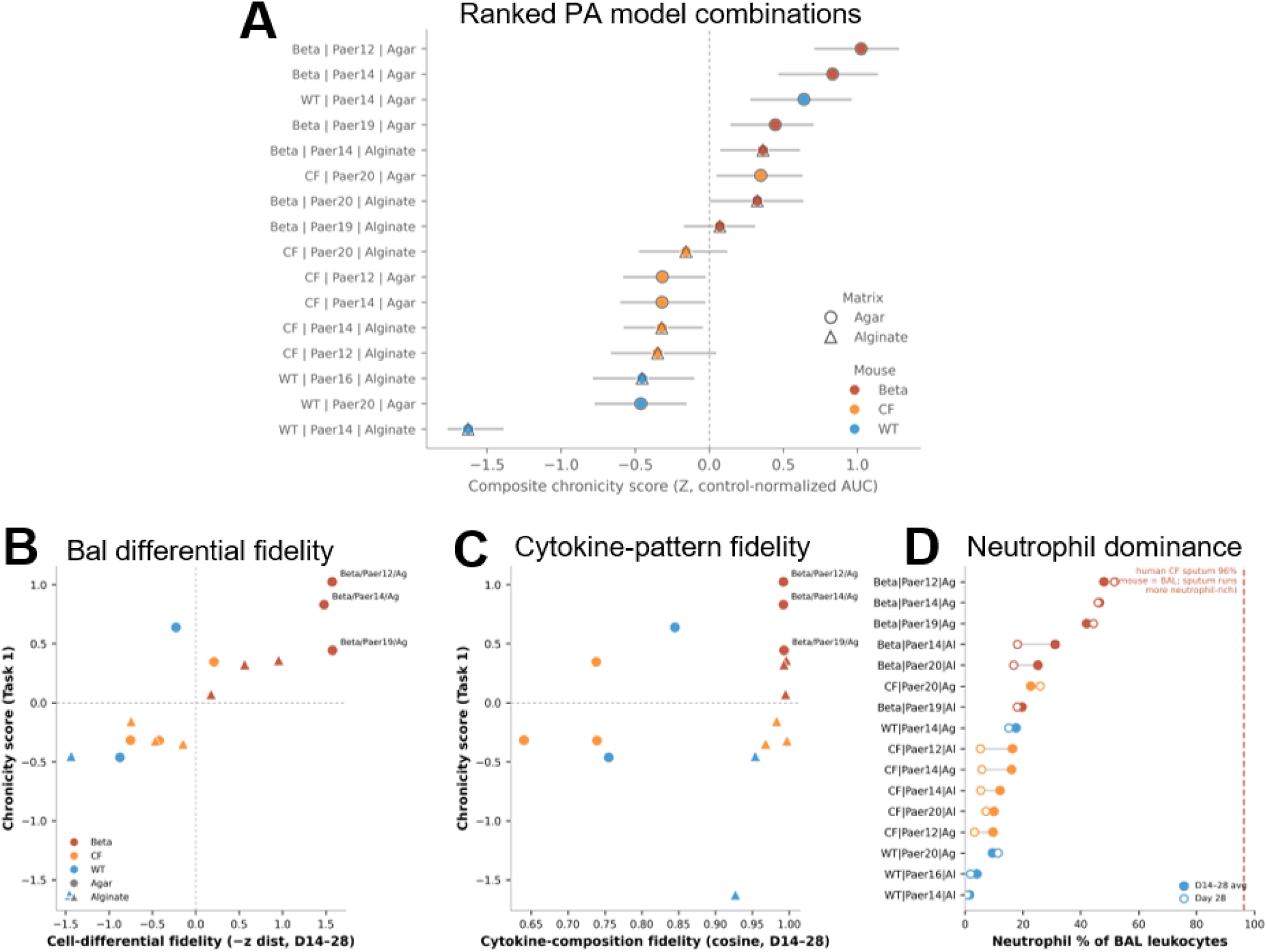
A) Composite chronicity ranking of the 16 Pa models with 95% bootstrap intervals. Color = mouse strain; circle = agar, triangle = alginate. B) Chronicity vs. neutrophil-profile (cell-differential) fidelity. C) Chronicity vs. cytokine-composition fidelity, shown as a supporting concordance check. D) Day-28 and chronic-window neutrophil % of BAL leukocytes by model vs. the human CF sputum reference; the gap is partly due to sampling compartment (sputum vs. BAL).

Persistent infection alone does not establish resemblance to human CF airway disease. We benchmarked each model against human Pa CF airway reference values (**Supplementary Table 1**) organized into the same six outcome families. Because human sputum and BAL are far more concentrated than mouse lavage, absolute biomarker levels are not comparable across species. Thus, we used the dilution-independent % BAL cell-differential profile (neutrophil, lymphocyte, macrophage, and eosinophil) during the chronic phase of infection (DPI14-28) standardized and compared to human differentials, which are overwhelmingly neutrophil-dominated. On this metric, the βENaC/agar models that led in chronicity were also the most human-CF-like: βENaC with Paer19, Paer12, and Paer14 in agar show the most neutrophil-dominated differentials, and the ranking held whether computed at Day 28 or averaged over the chronic window (**Figure 11B**,D). The cytokine composition (mouse KC and MIP-2 mapped to human IL-8) corroborates this ranking (**Figure 11C**). Intuitively, high chronicity alone does not confer fidelity, so the WT/Paer14/agar combination, which is chronic but has a low % BAL neutrophils was ranked low. Notably, even the most human-like models reach only ∼45–50% neutrophils during chronicity vs ∼96% in human CF sputum. Part of this gap is due to sampling compartment (human sputum is more neutrophil-rich than lavage), and the extent to which the remaining difference reflects model biology cannot be resolved by this comparison.

#### Down-selection of clinically relevant endpoints

Endpoint effect sizes relative to matched sterile-bead controls were evaluated together with statistical significance after false discovery rate (FDR) correction and persistence of the response through DPI28. Lung CFU, histopathology, neutrophils, and lymphocytes were among the strong, sustained discriminators (**Figure 12**).

**Figure 12.**
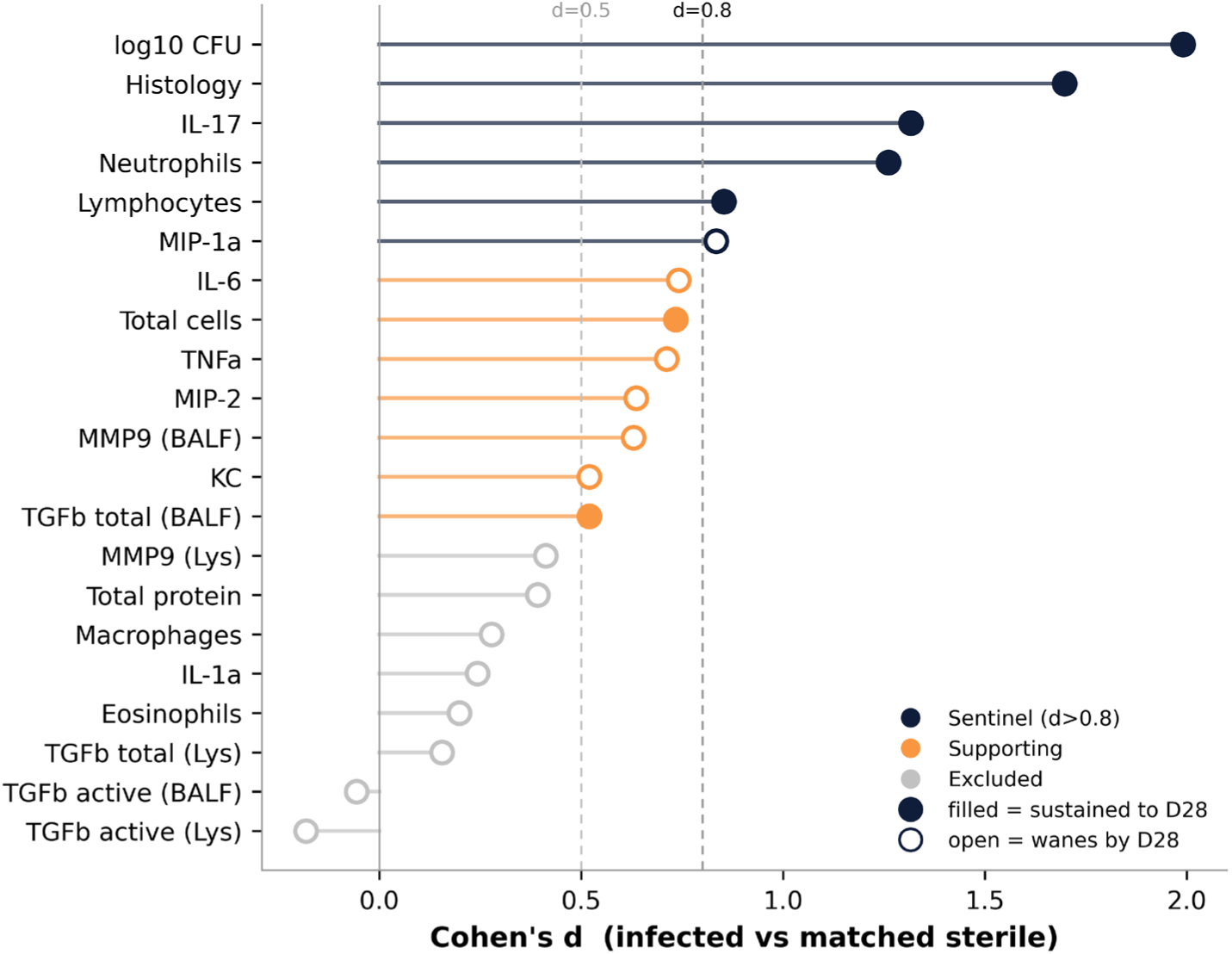
Endpoint down-selection. Effect size (infected vs. sterile) by tier; filled = sustained to Day 28, open = not sustained.

MIP-1α discriminated infected from control groups but waned by DPI28. IL-17 was also a strong discriminator, although interpretation of soluble mediators requires attention to values below detection. Lung CFU, neutrophils, lymphocytes, and histopathology provide a complementary core set of endpoints. BALF total TGFβ may provide an additional remodeling readout, whereas active TGFβ and MMP-9 require interpretation in the context of their distinct temporal profiles (Figures 8 and 12).

#### Correlation among endpoints

Group-level correlations among selected endpoints differed between agar and alginate. In alginate, bacterial burden was coupled to the host response: CFU correlated with neutrophils, histology, and remodeling markers (R ≈ 0.5–0.7), consistent with an association between bacterial burden and inflammation. In agar, inflammatory and remodeling markers were tightly correlated, but bacterial burden was largely decoupled from them. Thus, alginate showed stronger group-level associations between bacterial burden and host responses (**Figure 13A**). A formal analysis reinforced the matrix contrast (**Figure 13B–C**). The two matrices differ significantly in overall endpoint correlation structure (permutation test, p = 0.001). The bacterial burden-to-host coupling was significantly stronger in alginate for the cardinal readouts (CFU to histology (0.71 vs. 0.11 in agar), neutrophils (0.64 vs. 0.14), and MMP-9 (0.51 vs. 0.02), each with Fisher r-to-z difference p < 0.05. At the same time, agar produced significantly higher absolute levels of most disease readouts (CFU, neutrophils, lymphocytes, MMP-9, histology; all FDR < 0.05), with alginate higher only for IL-6, but the agar persistence advantage was strain-dependent. These results indicate different patterns of association across the matrices. Because endpoints were measured in separate cohorts and correlations were calculated at the group level, these analyses do not establish individual-animal relationships or causality.

**Figure 13.**
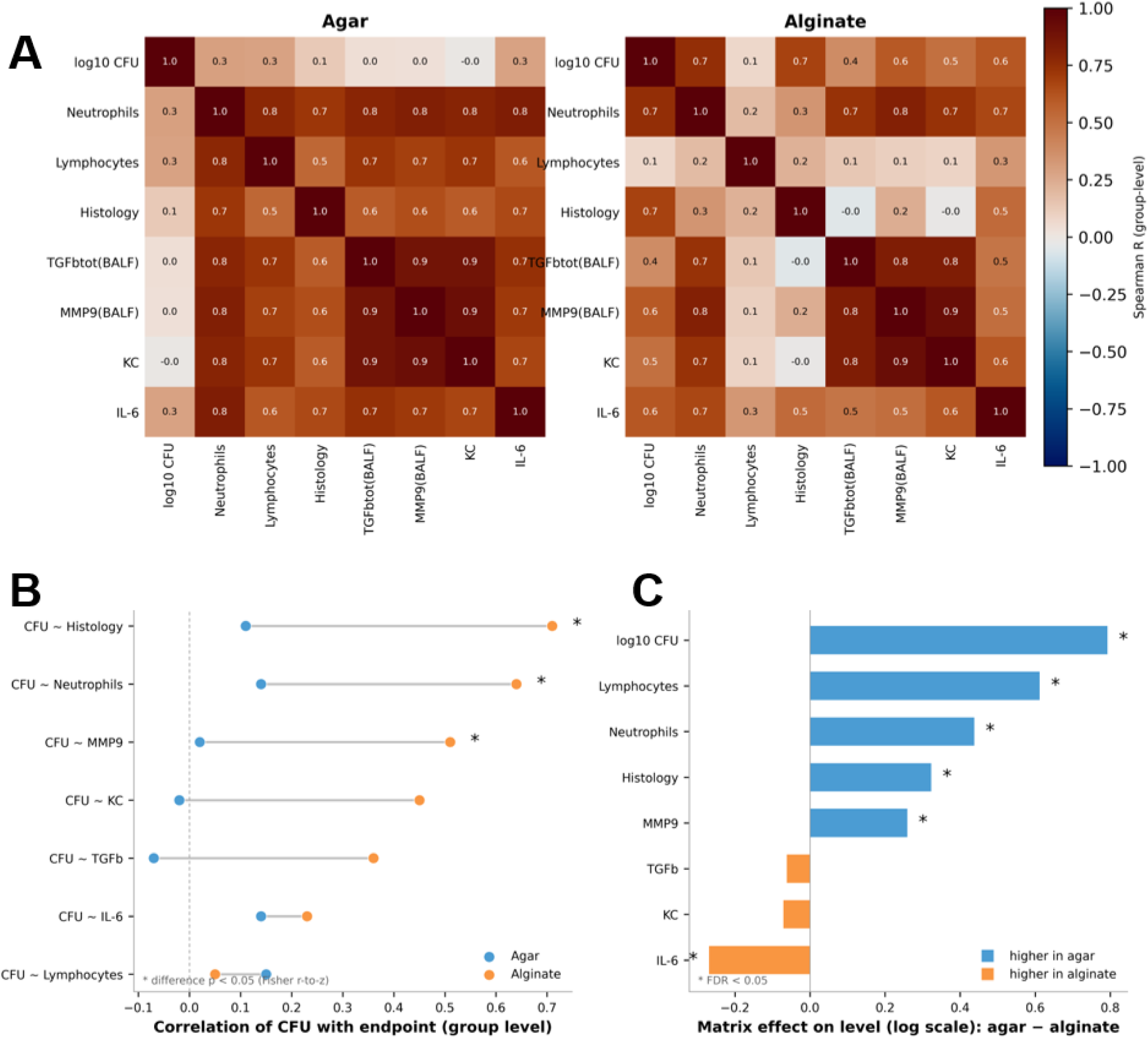
Group-level endpoint correlations by bead matrix. (A) Correlation matrices. (B) Correlations between lung CFU and host response endpoints by matrix (asterisks, Fisher r-to-z comparison, p < 0.05). (C) Matrix-associated differences in endpoint levels (asterisks, FDR < 0.05).

#### Comparison of chronicity and endpoint variability identifies preferred models

Because a key purpose of *in vivo* models is to evaluate drug candidates, we assessed how well the “post-infection signal” separated from the sterile baseline. We quantified this separation using the strictly standardized mean difference (SSMD, an accepted and robust metric for biological assays) for bacterial burden and neutrophil counts (CFU+neutrophils = assay quality). Plotting chronicity against assay quality (**Figure 14**) placed βENaC/Paer14/agar in the ideal quadrant, with high chronicity and a large separation between infected and control groups. βENaC/Paer12/agar was marginally more chronic but offered a narrower assay quality window. A few alginate models have clean windows but clear too quickly to serve as chronic models. This comparison describes separation from sterile-bead controls, not a demonstrated response to treatment.

**Figure 14.**
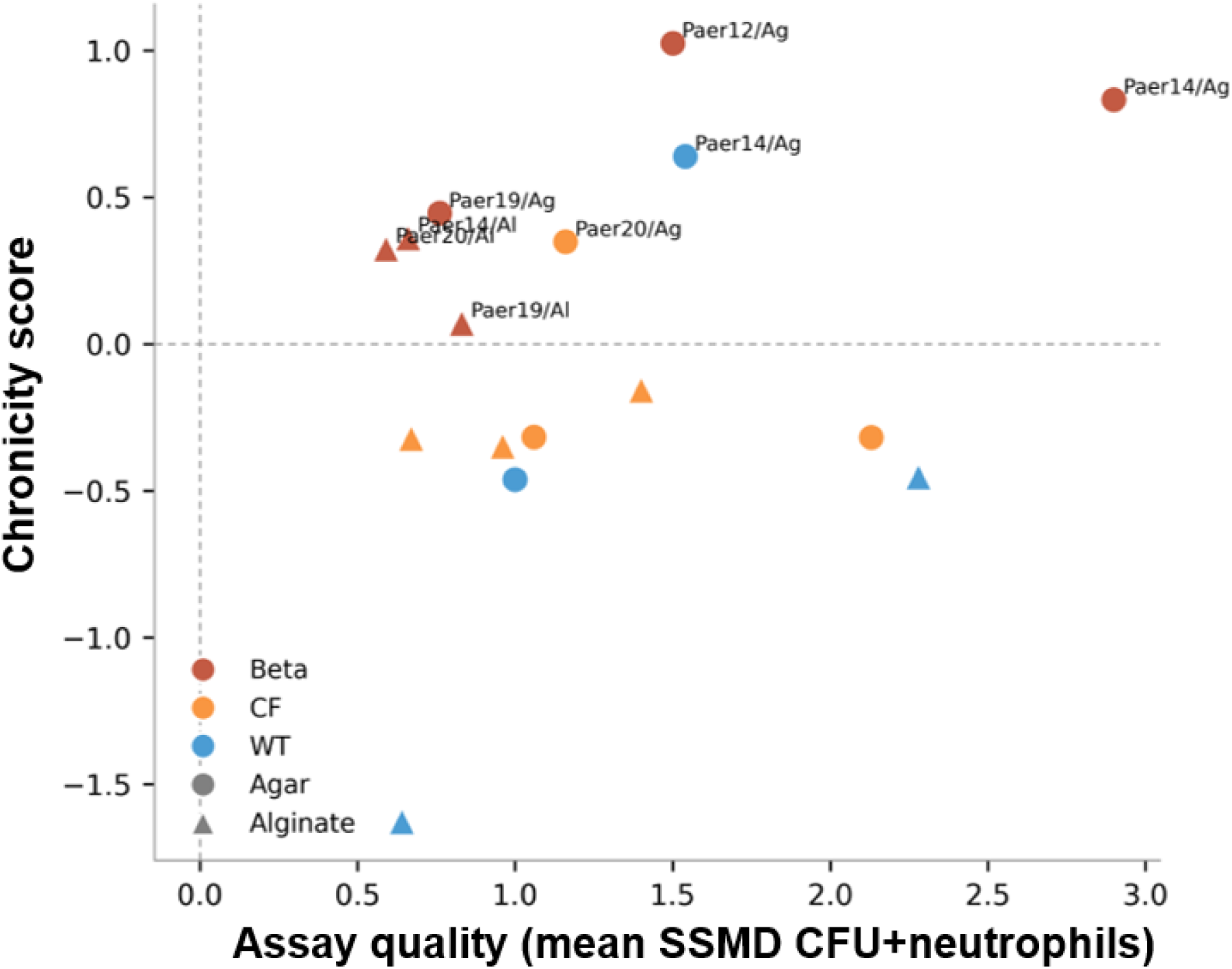
Chronicity vs. assay quality (mean SSMD on CFU and neutrophils). βENaC/Paer14/agar occupies the ideal upper-right region.

#### Power and sample-size guidance

Within-group biological variability on Day 28 was used to size future therapeutic cohorts. Bacterial burden was the noisiest endpoint, i.e., detecting a 1-log CFU reduction requires roughly 22–35 animals per group, depending on strain (**Supplementary Figure 7A**). Overall, inflammatory endpoints proved more efficient to test for large effects (**Supplementary Figure 7B**). We anticipated that βENaC mice, with their elevated baselines, would require larger cohorts. However, the data indicated that within infected groups at Day 28, βENaC mice are less variable than wild-type for neutrophils and cytokines, so they require fewer animals for those endpoints. These findings emphasize the importance of estimating sample size for the specific host background and primary endpoint.

Model rankings based on three sampling time points were similar to those based on all four time points (**Supplementary Figure 8A**). Separation between infected and control groups was greatest at DPI7–14, but sampling at DPI28 was necessary to assess chronic infection (**Supplementary Figure 8B**).

#### Practical considerations

WT mice are readily available and do not require maintenance of a breeding colony or genotyping. Both βENaC-Tg and F508del CF mice require breeding and genotyping, but reduced fertility and other husbandry challenges in CF mice make it more difficult to generate large cohorts. Including both sexes might improve the efficiency with which experimental cohorts can be assembled from these colonies, but sex differences were not systematically tested in our experiments (WT and βENaC-Tg all males cohorts, CF mice, mixed males/females). Although WT mice required larger cohorts for some endpoints, their lower per-animal costs generally favored the WT model for studies in which a muco-obstructive background was not essential. Conversely, the smaller cohorts needed for some inflammatory endpoints in βENaC-Tg mice may offset part of the additional cost of breeding and maintaining these animals. The relative cost of a study therefore depends on the endpoint, required sample size, and local breeding and husbandry costs.

## Discussion

We compared 16 combinations of bacterial strain, delivery matrix, and host genetic background across 25 measures of disease over 28 days. βENaC-Tg mice infected with Paer14 in agar beads sustained bacterial infection and airway inflammation, had among the most neutrophil-dominated airway inflammatory profiles, and showed a large separation between infected and control mice in lung bacterial burden. These characteristics favor this combination for studies requiring persistent infection in a muco-obstructive airway environment.

An important finding of this study is the association between bacterial phenotypic profiles and the capacity of clinical isolates to establish nonlethal lung infection in mice. Multivariate phenotyping has previously revealed coordinated changes during adaptation of Pa to the CF airway [37]. Here, phenotypic classes differed in their experimental infection outcomes, and the subsequent 28-day studies further demonstrated substantial isolate-dependent variation. Thus, bacterial phenotype should be considered a biological determinant of model performance rather than simply a variable to standardize. These data support an association between combinations of bacterial traits and infection outcome but do not establish which individual traits are necessary or sufficient for persistence. Independent validation using additional isolates and defined clinical histories will be important.

The choice of bead matrix influenced both the duration of infection and the relationship between bacterial burden and the host response. Agar-based infections were more persistent and generally produced larger infection-associated responses, favoring their use for studies of therapeutic efficacy. However, bacterial burden was weakly correlated with inflammatory measures. In alginate-based infections, bacterial burden was more closely associated with inflammation and histopathology, an association that may be relevant to human CF airway disease. These group-level correlations should not be interpreted as evidence that bacterial burden drives inflammation in individual animals. Whether a treatment-induced reduction in bacterial burden is accompanied by reduced inflammation will need to be tested directly in each model.

Across the tested combinations, βENaC-Tg mice generally supported more persistent infection than CF mice and had airway inflammatory cell profiles that more closely resembled those in human CF (**Supplementary Table 1**). They also exhibited less variability than WT mice for several inflammatory endpoints. Defective mucus clearance in βENaC-Tg mice [20,21,22] may contribute to bacterial persistence, consistent with prior findings in Scnn1b-Tg mice [23] and CF rats [26], without the same breeding and viability constraints as CF mice, which in turn might be more useful for studies that test Cftr-dependent phenotypes.

Mice remain the most practical species for systematic model optimization because of their genetic tractability, relatively low cost, and suitability for the large cohorts needed to compare multiple strain, matrix, and genotype combinations [18,46]. Larger animal models of CF, including rats, ferrets, and pigs, offer advantages in airway anatomy and physiology but are considerably more expensive and logistically challenging, limiting the number of experimental variables that can be tested simultaneously [19,26,46]. Among mouse backgrounds, CF mice present husbandry challenges — reduced fertility, failure to thrive, and neonatal tracheomalacia — that complicate the generation of large cohorts [19]. βENaC-Tg mice have normal fertility and lifespan after the neonatal period, making them more practical for powered studies, while CF mice may be more appropriate for questions specifically requiring CFTR dysfunction.

In non-CF bronchiectasis, Pa colonizes 12–30% of patients and is an independent predictor of accelerated lung function decline, increased exacerbation frequency, hospitalizations, and mortality [7,8,47]. Pa is also an increasingly recognized pathogen in advanced COPD, particularly in patients with frequent exacerbations and structural airway disease, where it is associated with poorer outcomes and therapeutic resistance [9,10]. In PCD, impaired ciliary motility produces mucus stasis and chronic infection patterns remarkably similar to CF, with Pa among the most common and clinically consequential pathogens [11,12]. These conditions share features that favor persistent infection: impaired mucociliary clearance, mucus accumulation, and sustained neutrophilic inflammation.

Because βENaC-Tg mice develop mucus obstruction through a mechanism independent of CFTR dysfunction, they may be particularly useful for studying aspects of chronic Pa infection common to several muco-obstructive diseases. Mucus hyperconcentration, impaired clearance, and spontaneous inflammation provide a host environment in which to study bacterial persistence and interventions directed at the infection or the associated airway disease.

For research questions that do not require a muco-obstructive host background, including antimicrobial pharmacokinetic/pharmacodynamic studies, anti-virulence compound screening, vaccine development, and studies of host–pathogen interactions, the WT/Paer14/agar model offers a practical alternative. This combination ranked third overall and was the highest-ranked model using an immunocompetent, genetically unmodified host. Ready access to WT mice and the absence of a need to maintain specialized breeding colonies facilitate larger studies and reduce costs, particularly for initial screening and dose-ranging experiments. Alginate-based models may be particularly informative when the association between bacterial burden and inflammation is of interest. In sum, model selection should depend on the biological question, the intended endpoint, and the resources available.

This study has several limitations. Even in the most neutrophil-dominated models, neutrophils accounted for approximately 45–50% of BAL leukocytes, compared with approximately 96% in human CF sputum. Differences in species, bacterial burden, and sample type likely contribute to this discrepancy. Although consistently worse as compared to controls, the overall pathology in Pa infected mice was moderate and non-progressive, suggesting that this single insult can generate long-lasting (up to DPI28) but likely time-limited pathology. This constitutes a built-in limitation of this model as compared to human CF lung disease, where the host is subject to repetitive airway insults (in the form of bacterial and viral infections) and the timeframe of chronic infection (symptomatic or asymptomatic) spans several years of CF patients’ life. Because sampling was terminal, temporal changes were inferred from separate groups rather than measured within individual mice. The relatively small cohorts (approximately six infected and four control mice per outcome per timepoint) also limited the precision of within-model estimates. The seven-day agar-bead screen guided isolate selection, and the tested 28-day combinations did not constitute a complete factorial design. Consequently, comparisons across strains, matrices, and hosts are partly confounded by the selection of different isolates. The host groups also differed in genetic background, sex composition, and age, limiting attribution of differences solely to CFTR dysfunction or mucus obstruction. Clinical metadata were incomplete, and the phenotypic associations require independent validation. Finally, semiquantitative histopathology scores provide less detailed information than quantitative morphometric analysis.

Future studies could determine whether serial passage in mice improves persistence or reproduces aspects of bacterial adaptation observed during human infection. Less invasive delivery methods could facilitate repeated infection studies, and quantitative image analysis could improve the reproducibility of histopathological assessments. Single-cell and spatial approaches could help define the bacterial and host populations involved in persistent infection.

All clinical isolates characterized in this study, except Paer16, have been deposited with BEI Resources, and genome sequences are available through NCBI. The availability of these isolates, together with the comparative model data and sample-size estimates and practical guidance, should facilitate independent evaluation and adoption of models suited to specific questions in chronic lung infection.

## Materials and methods

### Ethics statement

All animal procedures were approved by the Institutional Animal Care and Use Committee of the University of North Carolina at Chapel Hill and performed according to the principles outlined by the Animal Welfare and the National Institutes of Health guidelines for the care and use of animals in biomedical research. Work with infected animals was performed in approved BSL-2 facilities.

### Bacterial strains and in vitro characterization

The clinical Pa isolates used in this study were recovered from people with CF (**Table 1** and **Appendix** **Table 1**). Strains were extensively characterized using a clinically relevant phenotypic panel including growth rate (optical density kinetics), colony morphology, mucoidy (presence/absence of alginate overproduction), biofilm formation (crystal violet assay), swimming and twitching motility, protease production (skim milk agar), and antibiotic susceptibility (minimum inhibitory concentration determination for a standard panel) (**Appendix** **Table 2**). Whole-genome sequencing was performed on fifteen isolates selected for *in vivo* studies and assemblies were deposited in NCBI GenBank (accession numbers in **Table 1**). Strains were cultured fresh for each experiment. Culture modifications for specific strains (e.g., reduced agar melting temperature for heat-sensitive Paer12; Tween supplementation for small colony variants) are noted in **Table 1**. All clinical isolates except Paer16 have been deposited with BEI Resources.

Pa *in vitro* phenotyping panel included:

#### Mucoidy and pigmentation

Isolates were grown on LB agar (and on PIA for the 50-isolate panel) at 37 °C for 16–72 h. Colonies were scored smooth or mucoid. Mucoid colonies were shiny, raised and hard to swab or resuspend, and an isolate was called mucoid if it showed this at any time point. Pigment was judged by eye on a cotton swab.

#### Pyoverdine

Supernatants of 18-h shaken LB cultures were centrifuged (15,000 × g, 2 min) and filtered (0.2 µm). Fluorescence (excitation 398 nm, emission 460 nm) was read in triplicate, with blank subtraction.

#### Swimming

Colonies were stabbed with a toothpick into 0.3% agar LB (tryptone 10 g/L, yeast extract 5 g/L, NaCl 10 g/L) in deep 100-mm plates and incubated upright for 20 h at 37 °C. The diameter of the cloudy zone within the agar was measured.

#### Twitching

Colonies were stabbed to the bottom of 10 mL of 1% agar LB in tissue-culture-treated plates and incubated for 20 h. The diameter of growth at the agar–plastic interface was measured.

#### Protease

Cultures were adjusted to OD₆₀₀ 0.5 in LB, and 10 µL was spotted onto tryptic soy agar (TSA) with 1.5% milk and 1.5% agar. Clearing was scored from 0 to 3 at 20 and 48 h.

#### Doubling time

Static overnight cultures were diluted 1:100 into 96-well plates and incubated for 24 h at 37 °C with intermittent shaking. OD₆₀₀ was read every 15 min, with outer wells filled with water. After blank subtraction, ln(OD₆₀₀) was plotted against time, and two points about 3 h apart in log phase were used. Doubling time = ln 2 × Δt / ln(OD₂/OD₁). Paer8 grew too poorly in broth to be evaluated.

#### Quorum sensing

Filtered supernatant (25 µL) was mixed with 125 µL of log-phase reporter (OD₆₀₀ 0.5) in black clear-bottom 96-well plates. Both reporters were Δ*lasI*/Δ*rhlI* strains that cannot make their own signal. The Las reporter carried pRsaL-GFP (gentamicin 75 µg/mL), and the Rhl reporter carried prhlA, which drives luminescence (trimethoprim 200 µg/mL). The reporters were incubated for 10–12 h at 37 °C with shaking and read every 15 min. A single time point with a robust signal in all samples (about 8 h) was analyzed. Signal was blank-corrected and divided by OD₆₀₀.

#### Biofilm

For the 30-isolate panel, 1:100 dilutions of overnight cultures were incubated for 24 h in tissue-culture-treated 96-well plates. For the 50-isolate panel, cultures at OD₆₀₀ 0.1 were incubated for 24 h in borosilicate glass tubes at 37 °C with shaking (150 rpm). Adherent biomass was stained with 0.1% crystal violet for 15 min and solubilized in ethanol. Absorbance was read at 550 nm. In the glass-tube assay, PAO1 and a Δ*wspF* exopolysaccharide-overproducing mutant were included in every run.

#### Antibiotic susceptibility

Lawns were prepared from suspensions adjusted to OD₆₀₀ 0.5. Etest strips (aztreonam, ceftazidime, ciprofloxacin, colistin, meropenem, piperacillin, tobramycin) were applied and plates incubated for 16–18 h, and up to 48 h for slow growers. MICs were classified as susceptible, intermediate or resistant using CLSI breakpoints as compiled in [48]. In the 50-isolate panel, resistant isolates were further graded "hyper-resistant" when the MIC was at the strip maximum or above 8 × the resistance breakpoint. Isolates were called multidrug resistant (MDR) by the CDC/ECDC consensus definition [49]: intermediate or resistant to at least one agent in at least three of five classes. These were extended-spectrum cephalosporins, fluoroquinolones, aminoglycosides, carbapenems, and piperacillin or piperacillin/tazobactam.

#### Persistence (50-isolate panel)

Cultures at OD₆₀₀ ≈ 1 were challenged with tobramycin (30 µg/mL) or ciprofloxacin (5 µg/mL) at 37 °C with shaking. CFU were enumerated before treatment and at 16–18 h and 22–24 h. The detection limit was 10² CFU/mL, extended to 10¹ CFU/mL by plating 100 µL. Persistence at 24 h was expressed as the proportional log reduction, log₁₀(N₀/N₂₄)/log₁₀(N₀). Isolates resistant at the test concentration were not assessed.

#### Mutation frequency

Overnight cultures (LB, 300 rpm) were plated (100 µL, neat and 10⁻¹) on LB containing rifampin 300 µg/mL and incubated for 48 h. The inoculum was enumerated on LB. Frequency = rifampin-resistant colonies × dilution factor / inoculum CFU. Isolates with a frequency ≥ 2 × 10⁻⁷ (≥ 20 per 10⁸ cells) were classed as strong mutators. A *mutS* mutant served as positive control. Paer8 could not be assessed.

### Latent class analysis and phenotypic clustering

Phenotypic data from the *in vitro* characterization panel were subjected to latent class analysis (LCA) [50,51] using PROC LCA in SAS (SAS Institute, Cary, NC) [52]. The number of clusters was selected based on the Bayesian information criterion (BIC), following the simulation-based guidelines of Nylund et al. [53]. Associations with available clinical metadata were assessed using Kruskal-Wallis tests for continuous variables and Fisher exact tests for categorical variables. Unsupervised hierarchical clustering was performed on the same data for visualization.

### Whole-genome sequencing

Fifteen isolates selected for in vivo work were sequenced: Paer5, 11, 12, 13, 14, 16, 17, 19, 20, 25, 34, 35, 37, 38, and 41. Genomes were sequenced using a combination of Oxford Nanopore long reads and Illumina short reads, hybrid-assembled, and deposited in NCBI GenBank (See **Table 2** for accession numbers).

### Bacterial culture

Isolates were streaked on selective agar, and a single colony was grown overnight in 3 mL LB. A 0.5-mL aliquot was inoculated into 50 mL tryptic soy broth (TSB) in a vented 125-mL flask and shaken (300 rpm, 37 °C) to log phase (OD₆₀₀ 0.5–1.0; 1.5–5 h depending on strain). Cells were pelleted (1,500 × g, 10 min, 4 °C), resuspended in 1 mL TSB, washed twice in TSB (10,000 × g, 2 min), and resuspended in 0.5 mL TSB. OD₆₀₀ was measured on a 1:100 dilution, and the suspension was adjusted to a strain-specific target OD in 1 mL TSB. Target ODs were set empirically for each strain from its OD:CFU-per-bead ratio, because strains differ in how well they incorporate into agar. Strains with a high ratio also varied more between preparations.

### Bead preparation

#### Agar beads

Bacteria were cultured to the target optical density and mixed with molten agar (cooled to 48°C, or 46°C for heat-sensitive strains) at a concentration calculated to achieve 3.30 × 10^3 to 1.30 × 10^4 CFU/bead. Paer12 lost more than two logs of viable bacteria when exposed to the mineral-oil temperature, so its agar was held at 45 °C instead of 48 °C. Viability was tested at 25, 42, 45 and 48 °C in log-phase cultures. All other isolates used the standard procedure. Sterile control beads were made identically without bacteria. The agar-bacteria mixture was emulsified in heavy mineral oil by rapid stirring, then cooled to solidify beads. Beads were washed extensively to remove mineral oil, filtered through sequential mesh screens to select beads in the 100–300 µm diameter range, and quantified by imaging. Bacterial burden per bead was verified by homogenization and plating of aliquots. Target dose was 150–300 beads containing 1 × 10^6 to 2 × 10^6 total CFU per mouse.

#### Alginate beads

A mixture of sodium alginate solution and bacterial culture was dripped through a capillary needle tip into a CaCl_2_/NaCl crosslinking bath, producing calcium-alginate beads. Bead formation was monitored visually, and preparations failing quality criteria for shape (spherical) and size distribution (100–300 µm) were discarded and repeated. Multiple preparations were pooled to achieve the target bead count per cohort. Alginate beads required approximately one-tenth the bacterial input of agar beads. In a subset of experiments (A24 Option 1), 2% mucin was added to the alginate matrix; this modification was discontinued after demonstrating no improvement in infection outcomes over alginate alone.

### Animal models

#### Wild-type (WT) mice

Male C57BL/6J mice, 10-12 weeks-old were obtained from The Jackson Laboratory. Mice were allowed to acclimate for at least a week before experimentation.

#### CF mice

Homozygous congenic C57BL/6J gut-corrected F508del mice (Cftrtm1KthTg(FABPCFTR)1Jaw/Cwr) [54] were bred from heterozygous pairs obtained from the Case Western Reserve University CF Mouse Models Core. Gut correction permits maintenance without osmotic laxative but does not correct CFTR dysfunction in other organs; these mice exhibit reduced fertility, failure to thrive, and tracheomalacia. A breeding colony of >70 pairs was maintained to generate adequate experimental cohorts. Both sexes were used due to breeding constraints. Male mice were used when they reached 10-12 weeks of age, whereas females were used when their body weight approximated the one of their male counterparts (∼ 14 week of age).

#### βENaC-Tg mice

Male, congenic βENaC-Tg mice (B6N.Cg-Tg(Scgb1a1-Scnn1b)6608Bouc/J), 10-12 weeks old were used for the experiments. Hemizygous transgenic mice were bred at UNC with C57BL/6N WT mice (Taconic) to prevent genetic drift [22]. βENaC-Tg mice exhibit ∼20% neonatal mortality (postnatal day 5–15) due to mucus plugging but have normal lifespan and fertility after weaning.

All mice had food and water ad libitum. They were housed in temperature- and humidity-controlled BSL-2 rooms on a 12-h light/dark cycle. They were moved to the study housing at least 1 week before infection to acclimate. Cage density and identification were as follows: WT mice were housed five per cage and ear-notched, whereas CF and βENaC-Tg mice were identified and genotyped by toe clip before 7 days of age.

### Intratracheal instillation of Pa-laden beads

Bead aliquots were brought to room temperature and mixed before use, because cold suspensions can cause bronchoconstriction. Mice were weighed and anesthetized with intraperitoneal injection of 20 µL/g body weight of 1.25% sterile Avertin (2,2,2-tribromoethanol; stock 1 g/mL in tert-amyl alcohol, diluted in sterile saline and filtered, 0.22 µm). A surgical plane was confirmed by loss of the pedal reflex in all four paws. The ventral neck was shaved. Mice were placed supine on a heated board with eye lubricant and draped, and the skin was prepared with alternating 70% ethanol and betadine scrubs. Lidocaine (100 µL 2mg/ml freshly diluted in sterile PBS) was injected subcutaneously at incision site. A midline incision was made on the ventral portion of the neck, and the salivary glands were separated to expose the trachea. A 22G catheter with the needle retracted was inserted bevel-up into the trachea until the hub rested in line with the chin. This placed the tip in the lower trachea above the carina. The needle was withdrawn and breathing monitored. A 1-mL syringe, pre-loaded with 120µl of bacterial suspension, was connected to the catheter and a 50µl bolus was delivered over a few seconds, with the catheter left in place for 4–5 s. The target dose contained 150–300 beads and 1–2 × 10⁶ CFU. The incision was closed with forceps and tissue glue. Mice were observed and recovered on a warm pad (39–42 °C external reading) until ambulatory.

### Health monitoring

Health was scored with the mouse clinical assessment score for sepsis (M-CASS) [55]. Each of eight parameters was scored from 1 (normal) to 4 (severely abnormal). The parameters were body-weight loss, fur, activity, posture and movement, behavior, chest movements, chest sounds, and eyelids. Mice were assessed undisturbed with the cage lid off and, if needed, after gentle stimulation. The overall score is based on the two highest parameter scores. Monitoring frequency increased with the score: every 12 h at score 1, every 6 h during the day at score 2, every 4 h during the day at score 3, and hourly checks at the end of the day at score 4. Body weight and health status were recorded daily from DPI0–7 and three times weekly from DPI8–28. Mice meeting humane endpoint criteria, i.e., clinical score of 4 or weight loss equal to or greater than 30% of initial weight were promptly euthanized.

### Tissue collection and processing

At designated time points (DPI 7, 14, 21, and 28), cohorts of mice were euthanized. Sampling was terminal; each animal contributed data to a single timepoint. Separate cohorts of mice provided samples for the various outcomes analyzed:

#### Bacterial burden and lung tissue lysate cohort

Lungs and spleens were harvested aseptically and homogenized in phosphate-buffered saline (PBS), serially diluted, and plated for CFU enumeration. Values represent estimated whole-organ burden. Data were plotted as log10 (CFU + 1) per lung. Spleen CFU served as the indicator of systemic dissemination. The limit of detection was 10 CFU. An aliquot of lung homogenate (100 µL) was frozen whole, and the remainder was centrifuged (10,000 × g, 10 min, 4 °C). The supernatant (lung lysate) was aliquoted and stored at −80 °C for biomarker assays.

#### BAL and soluble mediators cohort

Mice were anesthetized with 2.5% Avertin (20 µL/g, intraperitoneally), and blood was drawn from the inferior vena cava for serum. The trachea was exposed and cannulated (sterile 20-gauge cannula, secured with suture). The lungs were lavaged twice with 800 µL sterile PBS, with each aliquot withdrawn and returned three times. The two fractions were pooled (typical recovery 1.3–1.5 mL) and the recovered volume was recorded as a quality-control measure. BAL was centrifuged (1,200 × g, 5 min). The supernatant (BALF) volume was collected, its volume recorded, and aliquoted for multiplex assay (200 µL), total protein (50 µL) and stored at −80 °C. The cell pellet was used to count total cells and prepare cytospins for differential cell counts (macrophages, neutrophils, eosinophils, lymphocytes). Cell-free BALF supernatant was analyzed for soluble inflammatory mediators (KC, MIP-2, MIP-1α, IL-17, IL-6, TNFα, IL-1α, IL-1β) by multiplex analysis (Millipore MILLIPLEX CytoMag 70K) and total protein (BCA assay, Pierce Biotechnologies). Remodeling markers (MMP-9, total and active TGFβ1) were measured in BALF and lung lysates by ELISA (MMP-9, ELISA Kit from Thermo; TGFβ1, R&D Systems Quantikine). Sulfated glycosaminoglycan (dermatan sulphate, keratan sulfate, heparan sulfate and chondroitin sulphate, i.e., GAGs) were quantified in lung lysates (ELISA Kamiya Biomedical Company).

#### Histopathology cohort

Mice were exsanguinated under terminal anesthesia. The thoracic block (lungs, heart, thymus, esophagus and trachea to the cricoid cartilage) was removed and immersion-fixed in at least 20 volumes of 10% neutral buffered formalin for 48–72 h. Immersion fixation was used instead of inflation fixation to avoid dislodging intraluminal mucus and cells. This preserved airway obstruction but gave less reliable assessment of the parenchyma. Lungs were trimmed into the five lobes (left, right upper, middle, lower, and accessory/cardiac), washed under running tap water for 30 min, and stored in 70% ethanol. The UNC Animal Histopathology Core processed and embedded the lobes in paraffin in a semi-sagittal orientation that maximizes the view of the main-stem bronchus. This view is seldom obtained in the accessory lobe. Sections were cut at 5 µm and stained with hematoxylin and eosin (H&E) for general morphology, Alcian blue–periodic acid-Schiff (AB-PAS) for glycoconjugates/mucins, and in selected cohorts, Picrosirius Red (PR) for collagen.

### Histopathology scoring

A semi-quantitative scoring system was applied to H&E and AB-PAS sections. Slides carried numerical codes, and scoring was done by an investigator blinded to treatment group. Each of the 5 lung lobes was assessed for the following lesions: 1) airway inflammation and parenchymal consolidation; 2) lymphocytic accumulation (peri-vascular, peri-bronchial or parenchymal aggregates); 3) epithelial hypertrophy (epithelial height more than 2–3 times normal); 4) mucous cell metaplasia (intracellular AB-PAS-positive material); 5) airway obstruction (intraluminal AB-PAS-positive material or inflammatory cells) (**Supplementary Figure 9**) and assigned a score from 0 to 4 with 0 = no pathology; 1 = sporadic abnormalities of unknown origin or technical artifacts; 2 = mild infection-related features involving one airway or vessel and less than 10% of the parenchyma; 3 = overt features involving two airways or vessels and 10–30% of the parenchyma; and 4 = severe features (including necrosis or edema) involving more than two airways or vessels and at least 30% of the parenchyma. The per-mouse score was the mean of the lobe scores (five lobes unless a lobe was damaged or lost). PR stain was evaluated descriptively rather than as scored sub-endpoint.

### Composite chronicity scoring

Each model’s endpoints were combined into a composite chronicity score defined as the area under the control-normalized curve from DPI7 to DPI28, standardized across models. Weighting favored the cardinal CF features: bacterial burden and neutrophils each received 40% weight, with the remaining 20% distributed among secondary markers (lymphocytes, cytokines, histology, remodeling). Control normalization used matched sterile-bead controls (same matrix and timepoint). Confidence intervals were obtained via stratified bootstrap resampling (n = 10,000 iterations). Sensitivity analyses varied the weighting scheme and control-reference definition to assess rank stability.

### Translational benchmarking

Each model was benchmarked against human Pa CF airway disease using dilution-independent metrics. The primary metric was the BAL cell-differential profile (neutrophil, lymphocyte, macrophage, eosinophil percentages), standardized and compared to the human CF differential compiled from published sputum and BAL studies. The relative cytokine composition (mouse KC and MIP-2 mapped to human CXCL8/IL-8) was used as a supporting concordance check (cosine similarity). Mahalanobis distance from the human reference profile was computed for each model.

### Therapeutic-sensitivity analysis

We calculated the strictly standardized mean difference (SSMD) between infected and sterile-bead control groups for selected endpoints to quantify separation between groups relative to their combined variability. SSMD was used to compare infection-associated responses among models; it does not directly measure response to treatment. We used SSMD rather than the classical Z′-factor because of the biological variability inherent in animal infection studies.

### Power and sample-size calculations

Within-group biological variability at DPI28 was used to estimate cohort sizes required to detect specified effect sizes (0.5-log and 1.0-log CFU reductions; proportional reductions in inflammatory markers) at 80% power with two-sided α = 0.05. Calculations were performed per endpoint and per strain using the observed standard deviations. Relative resource requirements were considered in light of cohort size, breeding, housing, and observed animal losses.

### Statistical analyses

Statistical significance for all quantitative 28 day longitudinal end-point assays was assessed using the following analysis scheme. Distribution of the data was checked visually with histograms and qqplots. If appropriate, data were log-transformed to achieve normality. Analysis consisted of a 2 way Anova, with Day and Strain as fixed factors and their interaction was included. Effect of Day was further evaluated for each strain. Multiple comparisons between the strains (means) were adjusted with the Tukey Kramer correction. P values < 0.05 were considered significant, if not the results were considered inconclusive and P values not displayed in the graphs. As illustrated in **Supplementary Figure 10**, this analysis yielded several relevant comparisons. At a more granular level, variables that were timepoint-dependent within the same strain were identified (i.e., variables that either declined or increased at different DPI, “Timepoints within one strain” level). In most cases, the number of subjects/timepoint was too low and the variability too high to reach significance when comparing individual time points. The second layer of analysis revealed differences of strains vs. sterile-bead Controls, a condition necessary to identify biologically relevant responses caused by instillation of bacteria-laden beads vs. sterile ones in mouse lungs (“Strains vs. Control” level). A third level of comparison revealed difference among strains, likely mediated by the interaction of bacteria with the matrix itself as well as the lung environment (“Different strains” level).

For the composite analysis, FDR correction was applied for multiple endpoint testing. Correlation differences between matrices were assessed using Fisher r-to-z transformation, and matrix-level differences in correlation structure were tested by permutation. The composite analyses were performed in Python using reproducible, annotated scripts.

## Data availability

All clinical Pa strains except Paer16 have been deposited with BEI Resources (see Methods). Complete genome sequences are available from NCBI (accession numbers in Table 1). The composite analysis pipeline and sample-size explorer are available upon request.

## Author contributions

Designing research study (MCW, ALB, RF), conducting experiments and acquiring data (TBF, TG, ALB, SLM, IH, ASV, MZ, SK, MP, SB, QS), institutional support (RB, RG), analyzing data (TBF, TG, ALB, SLM, IH, ASV, MZ, SK, MP, SB, QS, AC, JCS, MCW), writing manuscript (TBF, JCS, ALB, MCW). All authors read and approved the final manuscript.

## Acknowledgments

This work was supported by: the National Institute of Allergy and Infectious Diseases (NIAID), National Institutes of Health, under grant R21 AI174088 (to M.C.W.) and an NIH Pre-Clinical Models of Infectious Diseases (PCMID) contract (HHSN272201700036I, Task Orders A-24, A-43, and A-18); the Cystic Fibrosis Foundation Research and Development Program (ESTHER24R0); the NIDDK Cystic Fibrosis Research and Translation Core Center (P30 DK065988-21). All histopathological preparations were performed by the skilled staff of the UNC Lineberger Comprehensive Cancer Center Pathology Services Core which is supported in part by an NCI Center Core Support Grant (P30CA016086). BALF cytokine/chemokine analyses were conducted by the qualified staff of the UNC RespiratoryTRACTs Core. We thank the UNC Division of Comparative Medicine for supporting us in all matters regarding animal care.

---

**Supplementary Figure 1:**
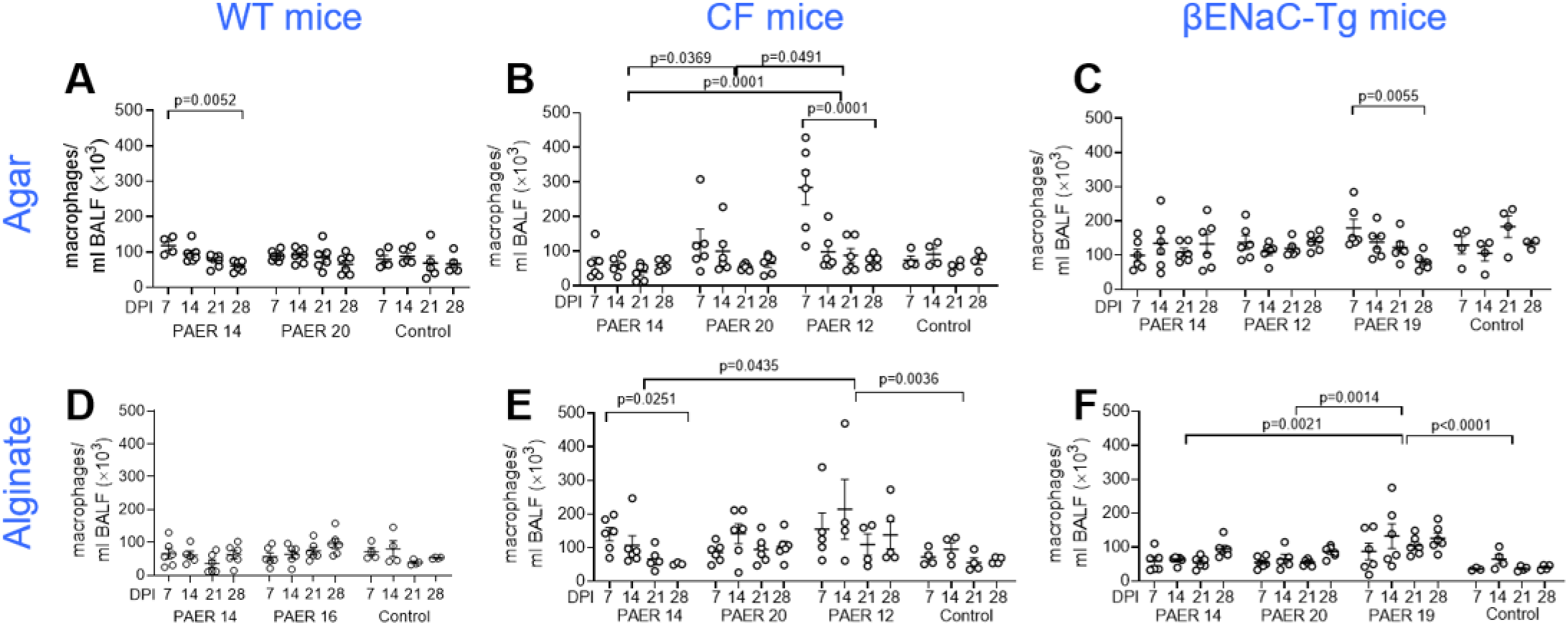
Longitudinal analysis of BAL macrophages across Pa strains, matrices, and hosts. A-C) Lung macrophages/monocytes in mice infected with Pa isolates embedded in agar. D–F) Lung macrophages/monocytes in mice infected with Pa isolates embedded in alginate.

**Supplementary Figure 2:**
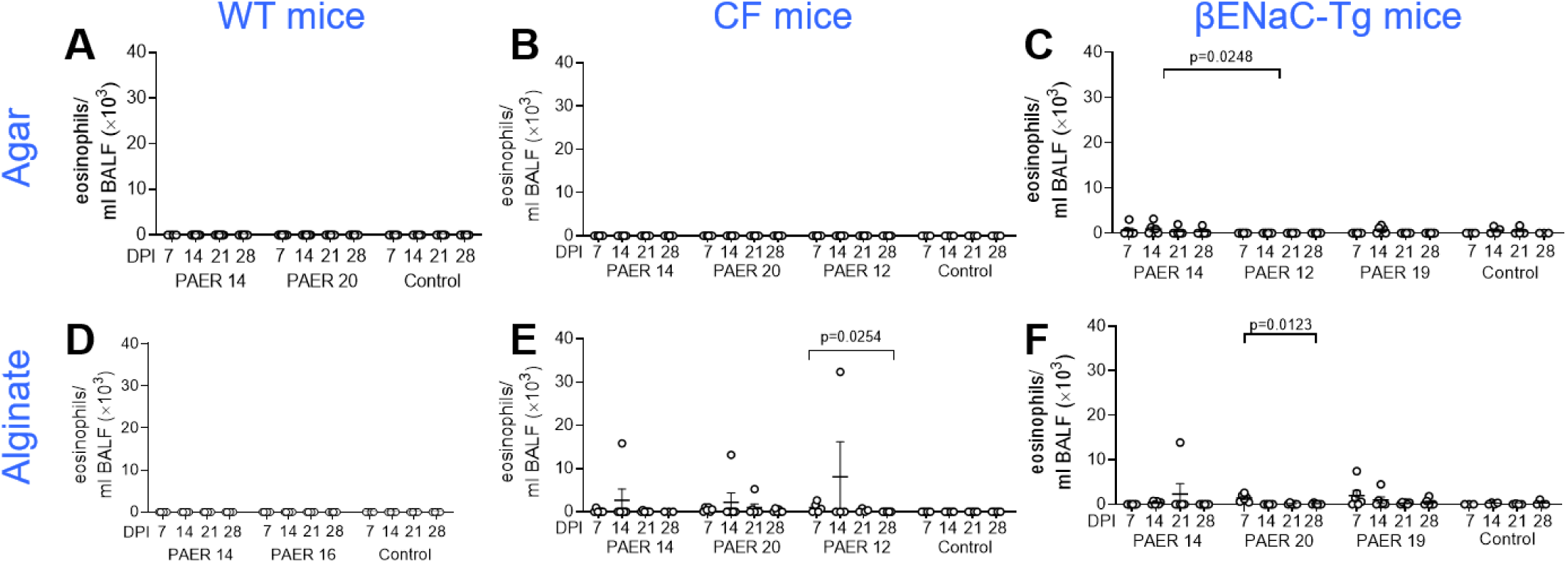
Longitudinal analysis of BAL eosinophils across Pa strains, matrices, and hosts. A-C) Lung eosinophils in mice infected with Pa isolates embedded in agar. D–F) Lung eosinophils in mice infected with Pa isolates embedded in alginate.

**Supplementary Figure 3.**
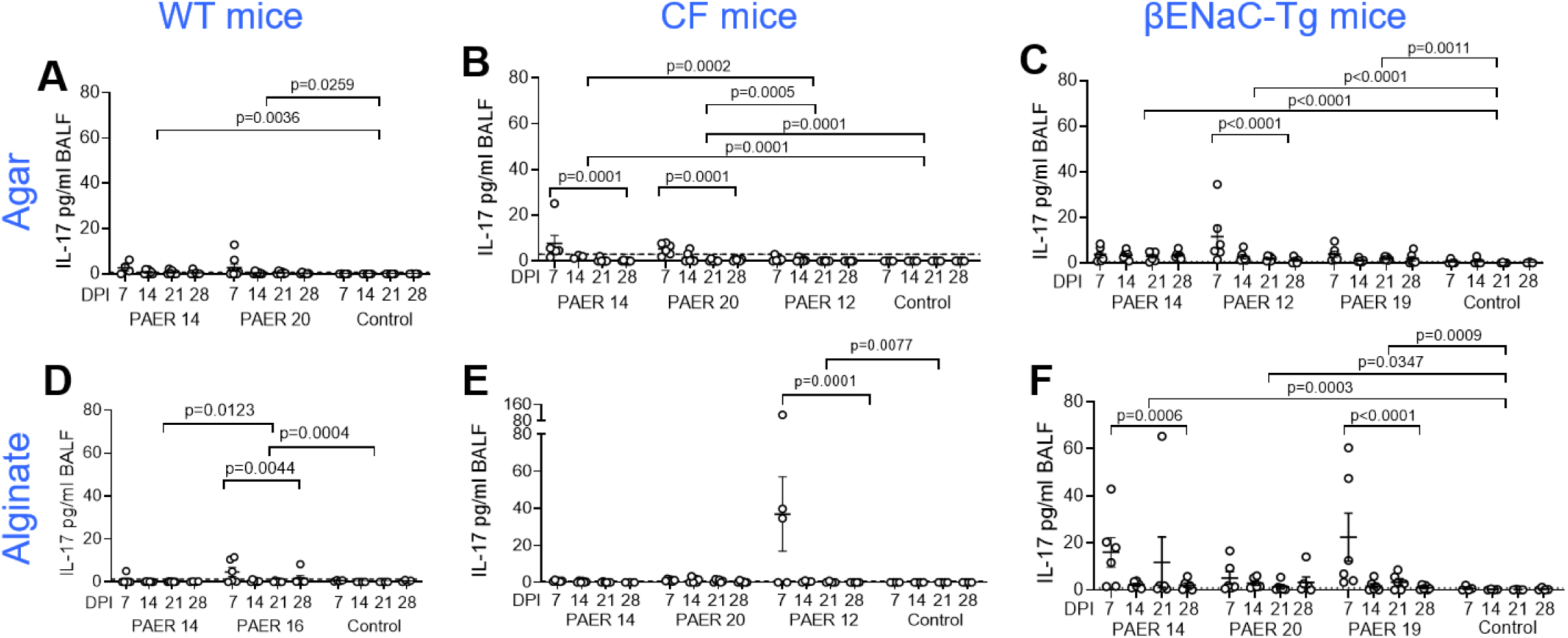
BALF IL-17 concentrations over time in mice infected with Pa isolates embedded in agar (A–C) or alginate (D–F).

**Supplementary Figure 4.**
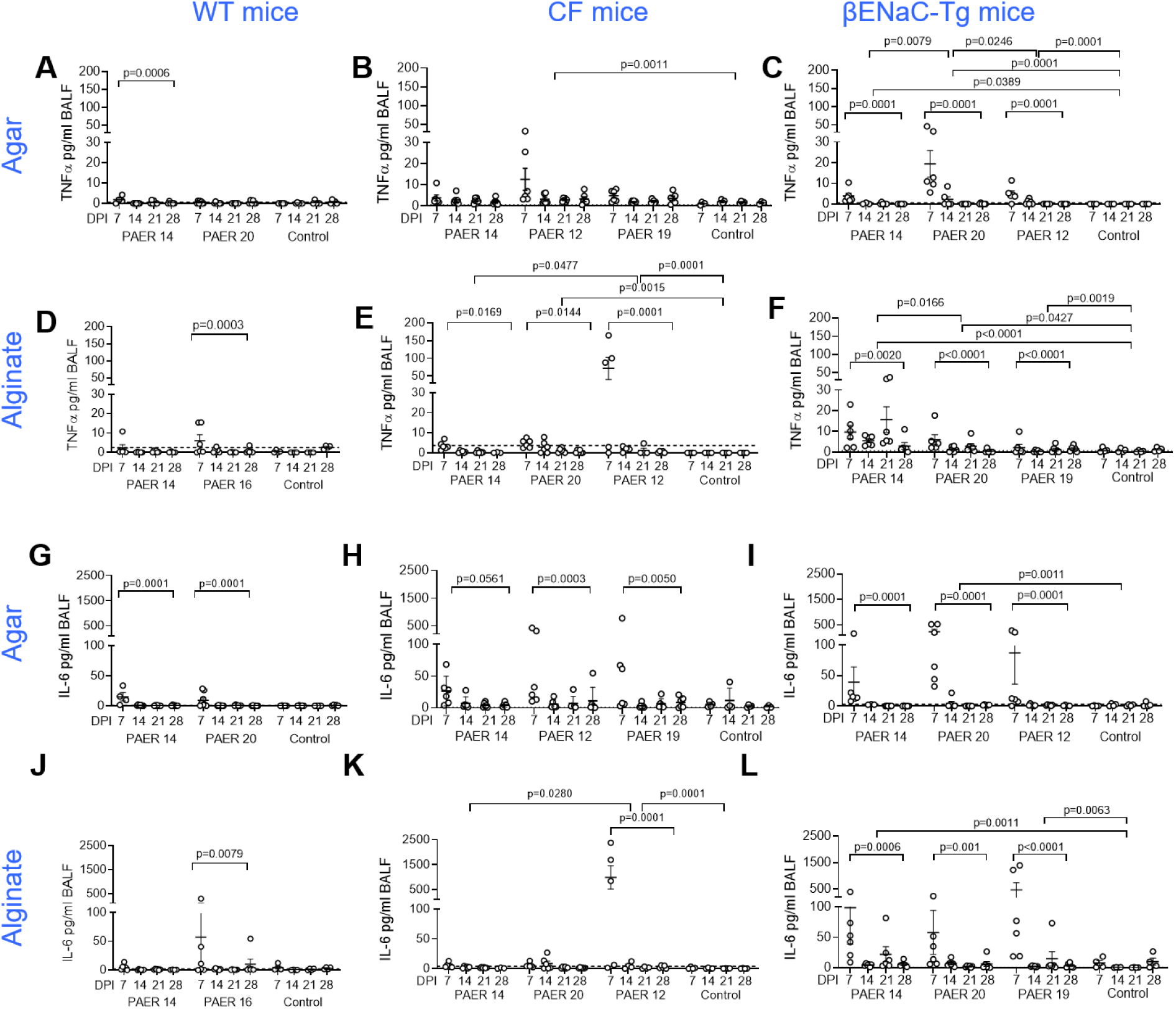
BALF TNFα and IL-6 concentrations over time in mice infected with Pa isolates embedded in agar or alginate.

**Supplementary Figure 5.**
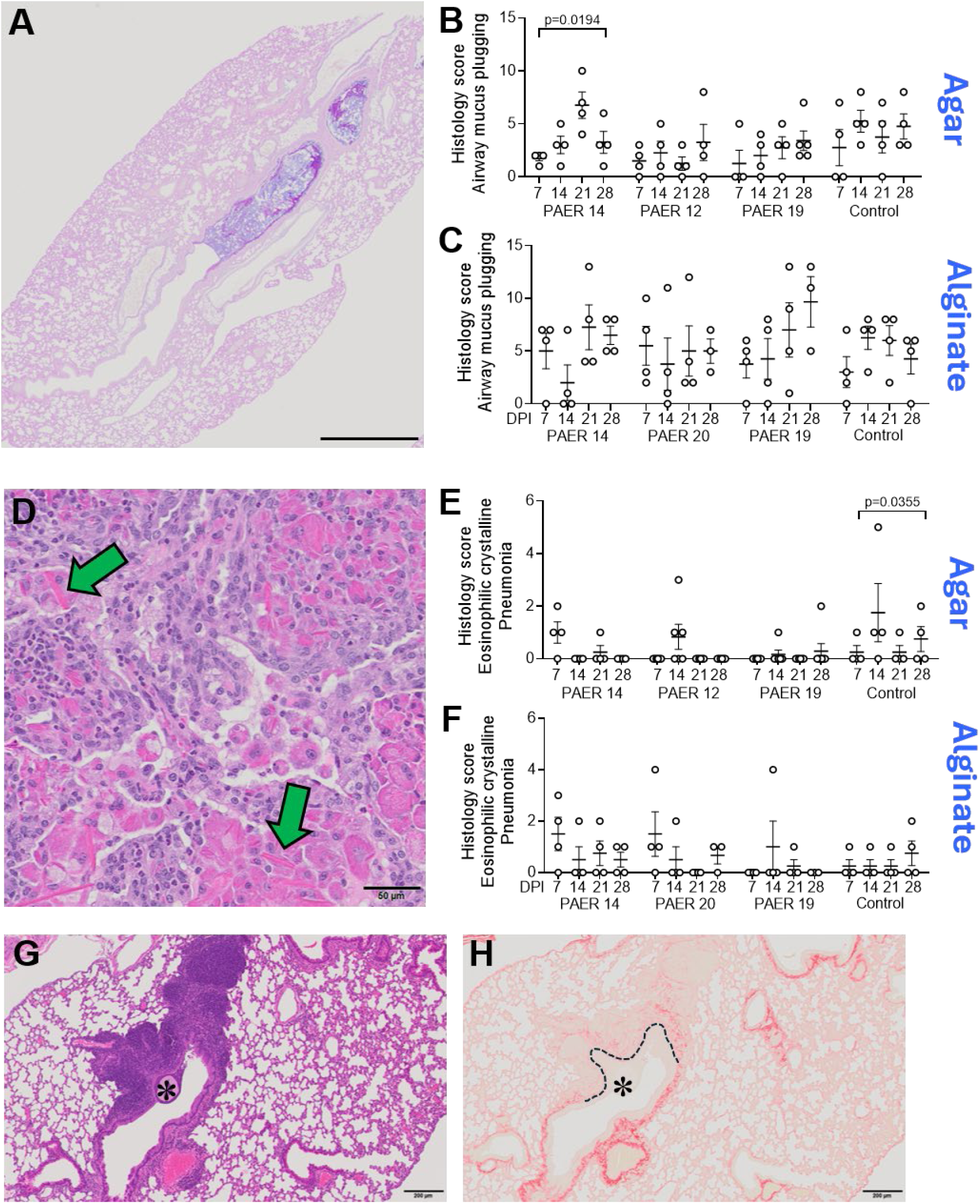
Supplementary Figure 5**. Additional histologic phenotypes of PA chronically infected mice**. **A**) Representative image of robust airway mucus obstruction in the proximal main stem bronchus of βENaC-Tg mice instilled with sterile beads. AB-PAS stain. Scale bar = 1mm. **B-C**) Semi-quantitative assessment of airway mucus plugging in βENaC-Tg mice infected with PA embedded in agar or alginate. **D**) Representative image of **eosinophilic crystalline pneumonia** lesion. Arrows = YM1/2 crystals. H&E stain. Scale bar = 50µm **E-F**) Incidence of eosinophilic crystalline pneumonia in βENaC-Tg mice infected with PA embedded in agar or alginate **G-H**) **Focal attenuations of Picrosirius Red stain** in the basal lamina adjacent to a tertiary lymphoid structure (TLS) (dotted line). H&E stain (**E**) and sequential section stained with PR (**F**). ✽ = PA-laden bead. Scale bar = 0.2mm

**Supplementary Figure 6.**
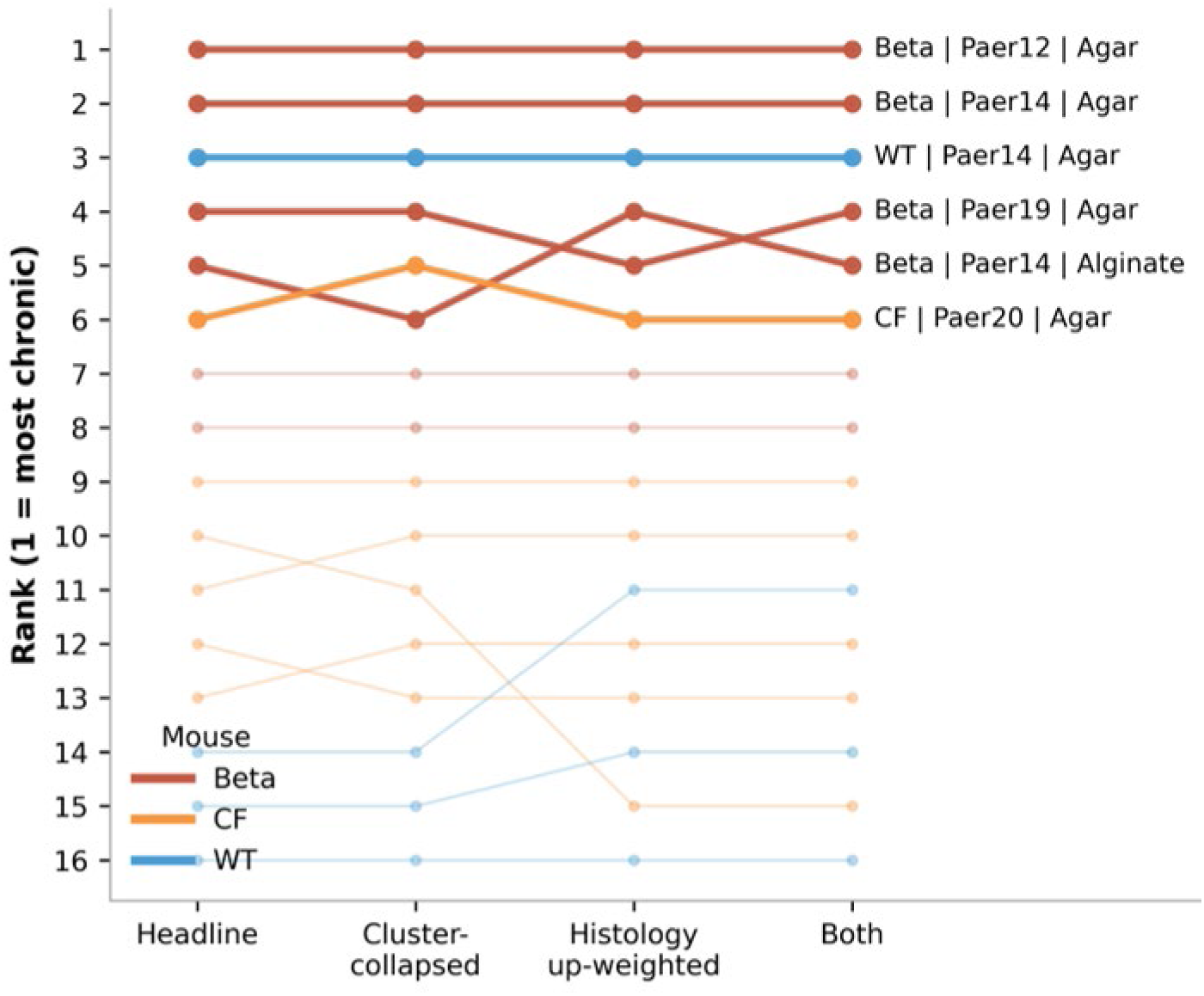
Rank stability across weighting schemes. The top three models are invariant; only the #4/#5 boundary shifts upon histology up-weighting.

**Supplementary Figure 7.**
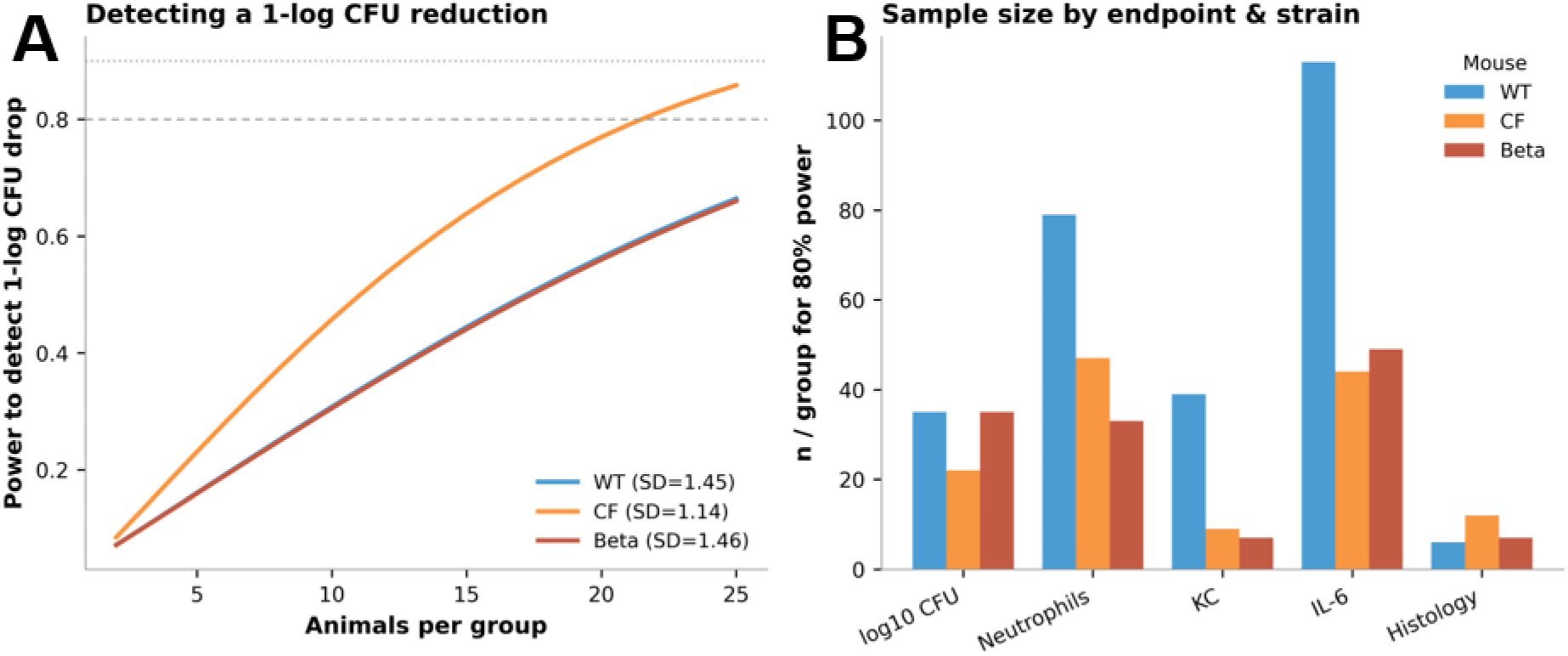
A) power vs. cohort size to detect a 1-log CFU reduction, by strain. B) animals/group for 80% power across sentinel endpoints and strains.

**Supplementary Figure 8.**
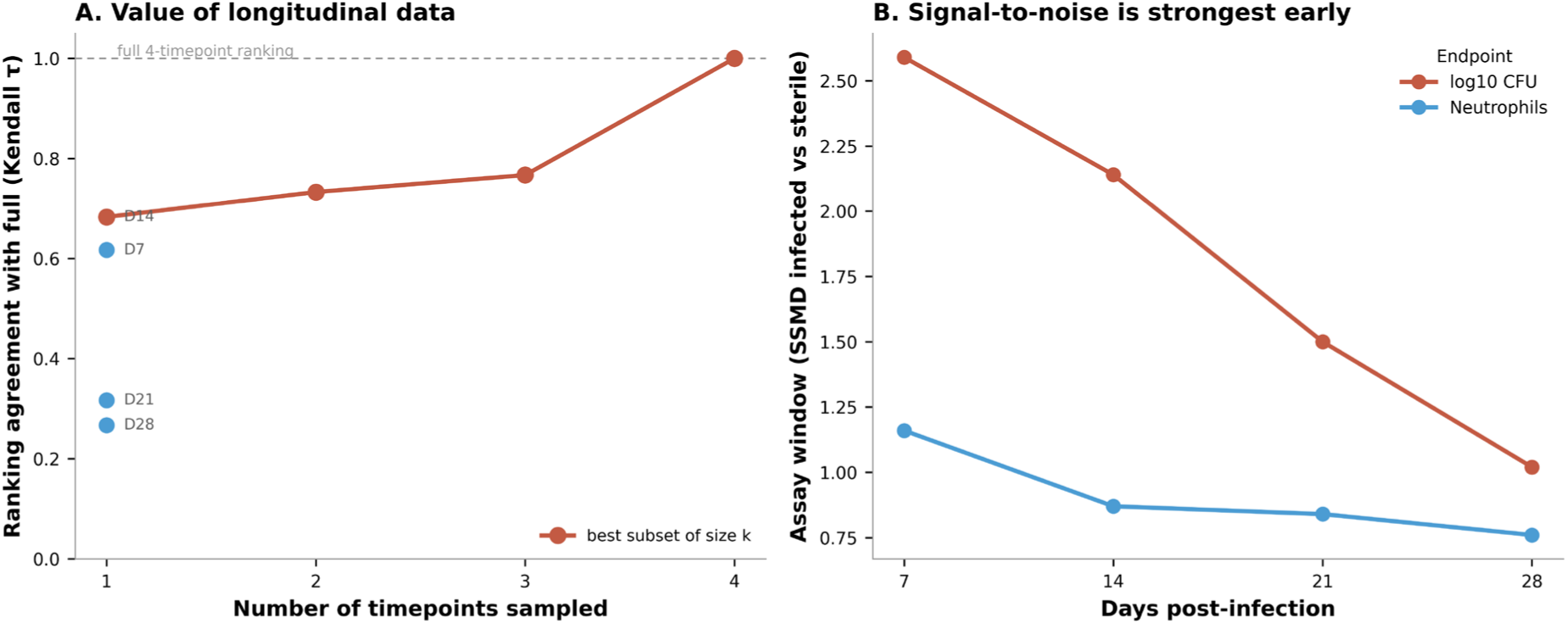
Value of longitudinal sampling. A) Ranking agreement with the full four-timepoint result vs. number of time points; DPI14 is the highest ranking single-day snapshot. B) Per-day assay window (SSMD) declines over time.

**Supplementary Figure 9.**
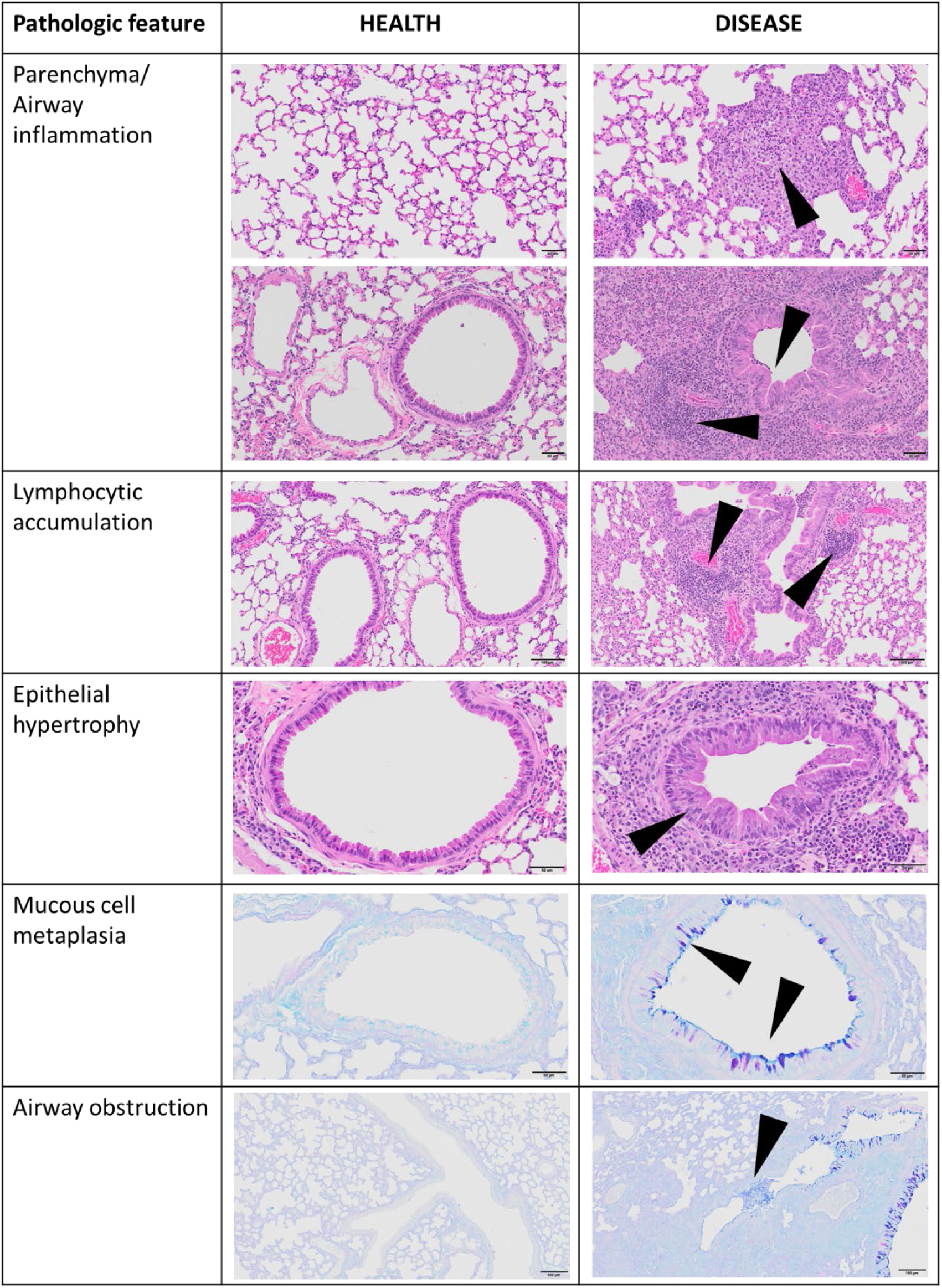
Representative micrographs of individual pathologic features evaluated to determine the overall histology score. All image pairs (i.e., health vs. disease) are captured at the same magnification.

**Supplementary Figure 10.**
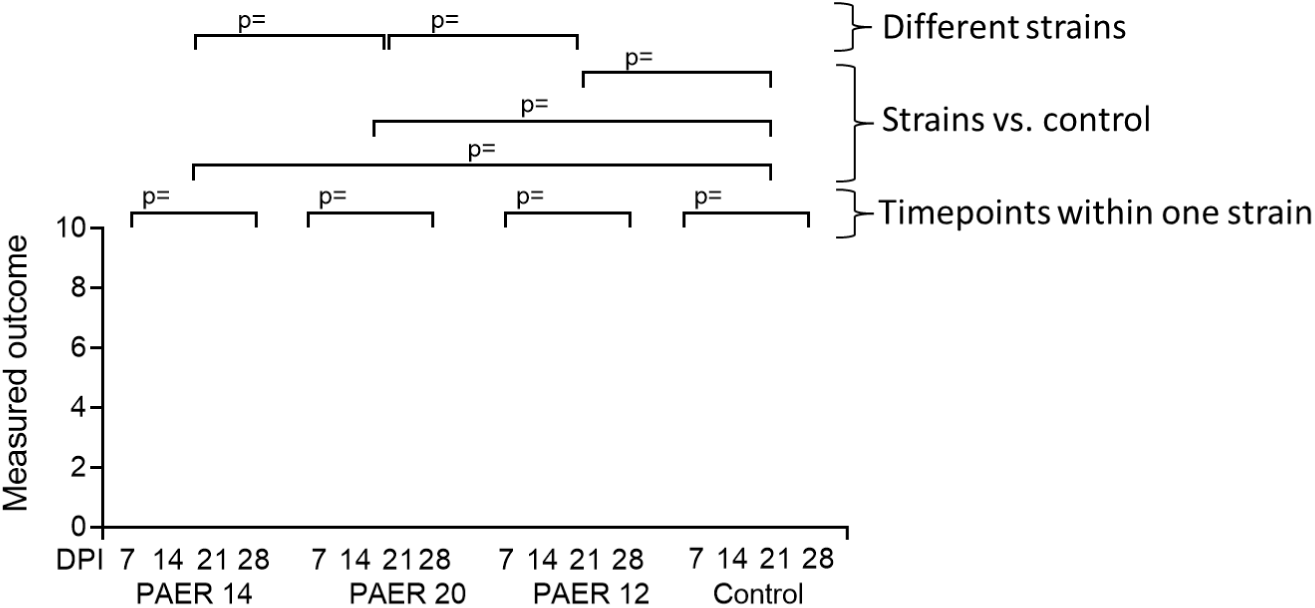
Schematic representation of the multiple comparisons statistical analyses performed in this manuscript.

**Table 1:**
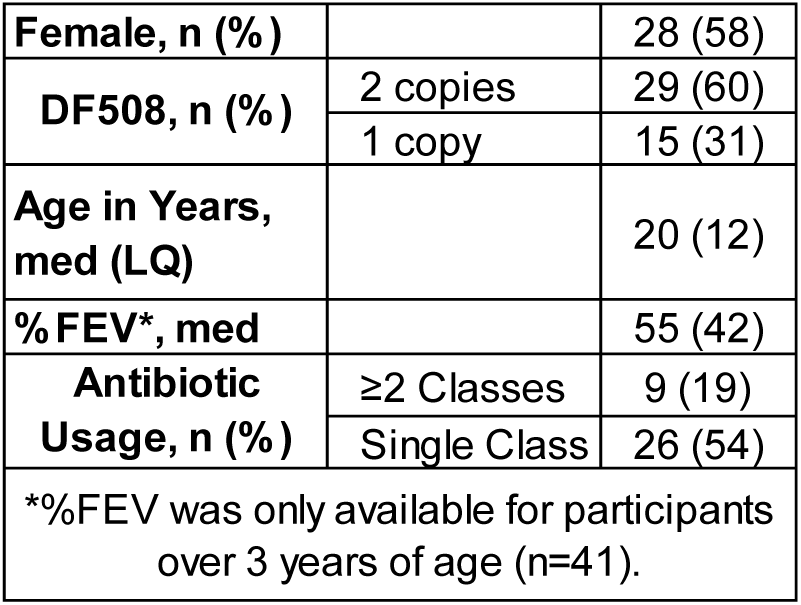
Patients characteristics *Antibiotic abbreviations CST = Polymyxin (colistin); Vanc = Glycopeptides (vancomycin); Lin = Oxazolidinones (Linezolid); BAC = Sulfonamide (trimethoprim-sulfamethoxazole); Dox = Tetracycline (Doxycycline); AZ = Macrolide (Azithromycin); TOB = Aminoglycosides (Tobramycin); CIP = Fluoroquinolone (ciprofloxacin); Beta = Beta-lactam (penicillins, aztreonam, cefepime)*

